# Olfactory Neuron-to-Glia Signaling Controls Olfactory Ensheathing Cell Development and GnRH-1 Neuronal Migration

**DOI:** 10.64898/2026.12.29.777309

**Authors:** Enrico Amato, Ed Zandro M. Taroc, Paul Chung, Fjodor Merkuri, Ravikumar Balasubramanian, Maria Samou, Stephanie B. Seminara, Marcos Simoes-Costas, Paolo E. Forni

## Abstract

Olfactory ensheathing cells (OECs) are specialized non-myelinating Schwann cell-like glia of the olfactory system that arise from neural crest-derived Schwann cell precursors. During embryonic development, OECs provide an essential cellular scaffold for organizing olfactory projections and for the migration of terminal nerve (TN) and gonadotropin-releasing hormone-1 (GnRH-1) neurons. Despite their developmental importance, the molecular signals controlling OEC formation remain poorly understood.

We previously identified Gli3 (GLI family zinc finger 3) as a critical regulator of OEC development. Gli3 loss of function disrupts neurogenesis in the nasal chemosensory epithelia and nearly abolishes OEC formation, accompanied by severe defects in TN projections and GnRH-1 neuronal migration. In contrast, Gli3 hypomorphic mutants show milder neurogenic and OEC defects, whereas conditional deletion of Gli3 in neural crest cells affects olfactory development but does not prevent OEC formation. Together, these findings suggest that GLI3 regulates OEC development largely through inductive, non-cell-autonomous signals originating from the developing olfactory system.

Transcriptomic analyses of Gli3 mutants revealed altered neuronal identity and signaling programs, together with broad changes in glial pathways involved in axon-glia interactions. CellChat analysis identified neuregulin-1 (NRG1) signaling as a prominent component of neuron-glia communication, suggesting that NRG1 may provide an inductive signal for OEC development. Consistent with this hypothesis, loss of Nrg1 resulted in an approximately 80% reduction in Sox10-positive glial cell density at the olfactory bulb surface and forebrain junction, disrupted olfactory and TN connectivity, and impaired GnRH-1 neuronal migration into the brain, phenocopying key aspects of the Gli3-null phenotype.

Analysis of whole-exome sequencing data from individuals with congenital hypogonadotropic hypogonadism revealed enrichment for rare homozygous missense variants in the ERBB2 *(erb-b2 receptor tyrosine kinase 2)* gene, which encodes a key receptor for NRG1 signaling.

These findings identify NRG1 as a critical signal controlling OEC development and support a model in which GLI3 regulates OEC formation largely through non-cell-autonomous mechanisms. Our results reveal a conserved requirement for NRG1 signaling in Schwann cell development within the olfactory system and highlight reciprocal neuron-glia communication as a key mechanism coordinating OEC formation, olfactory and TN connectivity, and GnRH-1 neuronal migration, thereby linking early olfactory development with the establishment of the reproductive axis.

## Introduction

Olfactory ensheathing cells (OECs) are specialized Schwann cell (SC)-like glia associated with the olfactory system. OECs and SCs arise from neural crest-derived Schwann cell precursors (SCPs) but acquire distinct molecular identities during development (Barraud et al., 2010; Forni et al., 2011; Perera et al., 2020; Pingault et al., 2013; Taroc et al., 2025). OECs are characterized by expression of Sox10 (SRY-box transcription factor 10), Fabp7 (fatty acid binding protein 7), Nell2 (neural EGFL like 2), Reln (reelin), and Alx3 (ALX homeobox 3), whereas developing SCs acquire canonical peripheral glial and myelination markers such as Mpz (myelin protein zero), Mbp (myelin basic protein), Mal (mal, T cell differentiation protein), and Cdh6 (cadherin 6) (Taroc et al., 2025). Sox10 is among the earliest markers of developing OECs, and its loss disrupts OEC differentiation, olfactory and terminal nerve (TN) projections, and migration of gonadotropin-releasing hormone-1 (GnRH-1) neurons (Barraud et al., 2013; Pingault et al., 2013). Despite their developmental importance and regenerative potential (Phelps et al., 2025), the signals that specify OECs from SCPs remain poorly understood (Perera et al., 2020; Rich et al., 2018).

In peripheral nerves, SCP and SC development is strongly regulated by axon-derived neuregulin-1 (NRG1) signaling through ERBB2/ERBB3 receptor complexes. NRG1 promotes SCP survival and proliferation, maintains Sox10 expression, and regulates subsequent SC differentiation and myelination (Birchmeier and Nave, 2008; Britsch et al., 2001; Garratt et al., 2000; Meyer and Birchmeier, 1995; Michailov et al., 2004; Yang et al., 2022). Recent findings indicate Nrg1 as a possible inductive signal controlling NC-derived craniofacial mesenchyme (Erickson et al., 2026). Whether an NRG1-mediated neuron-to-glia signaling mechanism controls OEC development in the embryonic olfactory system has not been explored.

OEC development is particularly relevant to the formation of the GnRH-1 neuronal system. GnRH-1 neurons originate in the developing nasal region and migrate along TN projections into the brain, where they ultimately contribute to the hypothalamic-pituitary-gonadal axis (Giacobini et al., 2004; Schwanzel-Fukuda et al., 1989; Schwanzel-Fukuda and Silverman, 1980; Taroc et al., 2017; Wray, 2001). Their migration requires coordinated development of TN projections and OECs (Barraud et al., 2010; Barraud et al., 2013; Pingault et al., 2013; Su and He, 2010). Defects in this developmental process can contribute to congenital hypogonadotropic hypogonadism (HH), including Kallmann syndrome (KS), in which reproductive dysfunction is associated with olfactory deficits (Balasubramanian et al., 2011; Grinspon, 2022; Lewkowitz-Shpuntoff et al., 2012).

Previous studies of Gli3 extra-toe (Gli3^Xt/Xt^) mutants found reduced olfactory neurogenesis accompanied by an almost complete loss of OECs, whereas reduced olfactory neurogenesis in Ascl1KO (achaete-scute family bHLH transcription factor 1) mutants only reduces OEC formation (Taroc et al., 2020). These data suggested that OEC development and expansion in the nasal region are coordinated by chemosensory neurons. The disproportionate severity of the OEC phenotype further suggested that GLI3-dependent olfactory neurons may provide inductive signals required for OEC development. Here, by analyzing transcriptional changes in Gli3 mutants, we found broad genetic changes that do not necessarily prevent OEC differentiation. However, in Gli3 KO we identified increased Nrg3 (neuregulin 3) and reduced Nrg1 expression secondary to reduced neurogenesis and aberrant differentiation in the developing olfactory system. Based on these results, we explored the role of NRG1 signaling in controlling OEC formation. We found that loss of Nrg1 is sufficient to impair OEC formation, olfactory development, and GnRH-1 neuronal migration into the brain. Analysis of human exome sequencing data identified rare ERBB2 variants in individuals with congenital hypogonadotropic hypogonadism, including KS.

These findings identify NRG1-ERBB2/3 signaling as a candidate axon-to-glia inductive pathway required for normal OEC development, analogous to its role in peripheral SC development, and suggest this signaling axis as a candidate mechanism contributing to KS.

## RESULTS

### Single-cell analysis of Gli3 KO mice reveals disrupted neurogenesis in the olfactory epithelium

Gli3 loss-of-function (LOF) compromises neurogenesis in the developing olfactory area, resulting in defective nasal chemosensory epithelia and a nearly complete absence of OECs (Taroc et al., 2020) (Fig. 1A-B′,H-I‴). To gain a broader view of the transcriptional changes underlying defective olfactory development in Gli3 mutants, we performed single-cell RNA sequencing (scRNA-seq) on the developing nasal region of E14.5 wild-type (WT) and Gli3^Xt/Xt^ knockout (KO) embryos (Fig. 1C-G).

**Figure 1.**
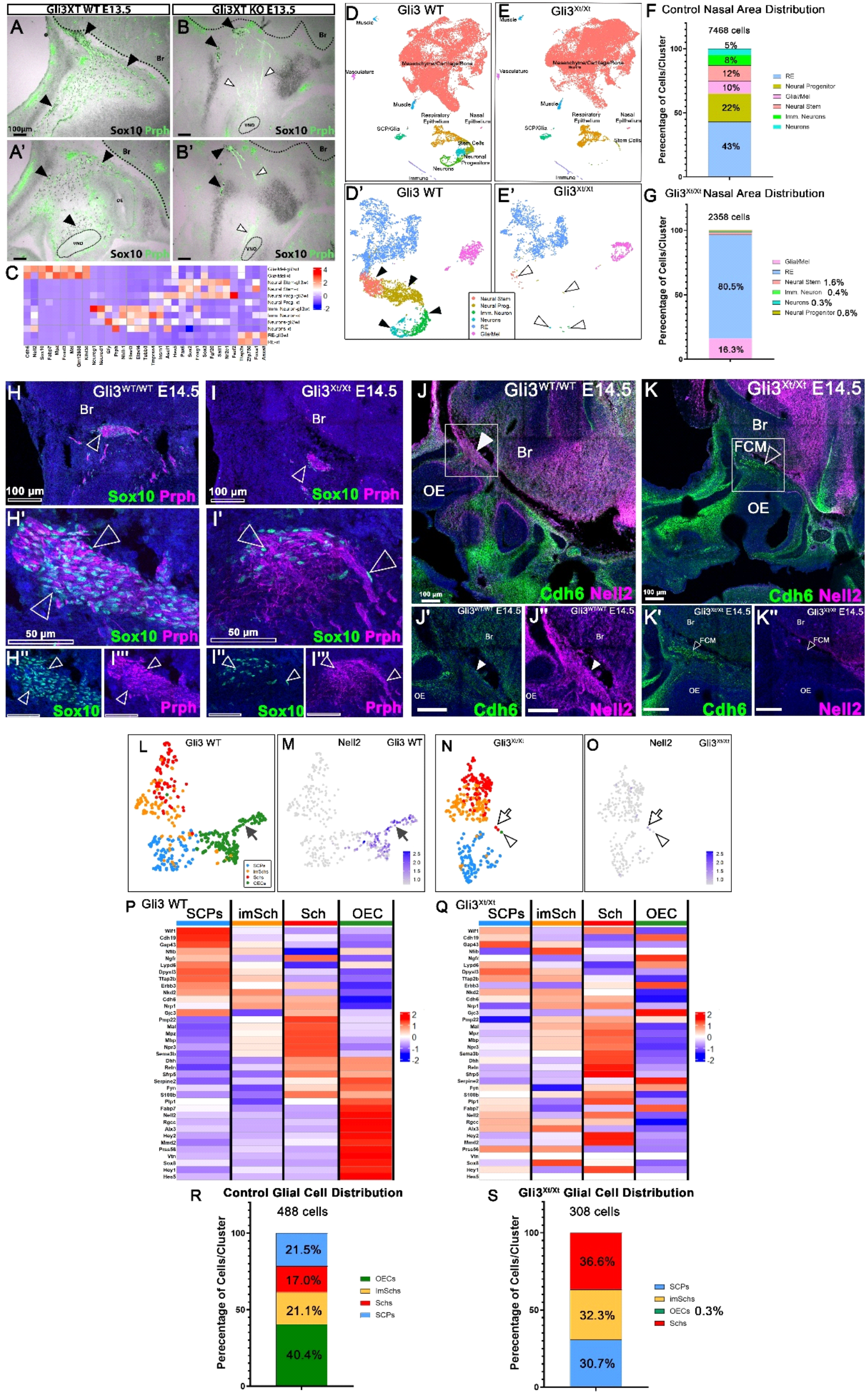
Gli3 loss severely reduces olfactory neurogenesis and nearly eliminates olfactory ensheathing cells. (A-B′) Representative E13.5 nasal sections from wild-type (A and A′) and Gli3^Xt/X^t (B and B′) embryos labeled for Sox10 and peripherin (Prph). Wild-type embryos show abundant Prph-positive neuronal projections associated with Sox10-positive glia (filled arrowheads). Mutants exhibit markedly reduced neuronal projections and a near-complete absence of associated Sox10-positive cells (open arrowheads). Dotted lines delineate the brain boundary. (C) E14.5, heatmap showing expression of selected cell-type markers in respiratory epithelial cells, stem cells, neuronal progenitors, neurons, and Schwann cell precursors (SCPs)/glia from wild-type and mutant samples. (D-E′) Single-cell transcriptomic data at E14.5 of wild-type (D) and Gli3^Xt/Xt^ (E) samples, with enlarged views of the indicated nasal cell populations (D′ and E′). Neuronal progenitor and neuronal populations present in wild-type samples (filled arrowheads) are markedly depleted in mutants (open arrowheads). (F and G) Relative representation of the indicated nasal cell populations among wild-type cells (F) and mutant cells (G). Percentages describe the composition of recovered cells rather than absolute tissue cell numbers. (H-I‴) Representative E14.5 sections labeled for Sox10 (green) and Prph (magenta). Enlarged merged images (H′ and I′) and individual channels (H″-H”’ and I″-I”’) show numerous Sox10-positive cells associated with neuronal projections in wild-type embryos, whereas only sparse Sox10-positive cells remain near the brain in mutants. (J-K″) Representative E14.5 sections labeled for Cdh6 (green) and the OEC marker Nell2 (magenta), shown as merged images (J and K) and individual channels (J′-J″ and K′-K″). Nell2-positive OECs are present at the olfactory-brain interface in wild-type embryos (filled arrowheads), whereas the corresponding region in mutants lacks detectable Nell2 labeling (open arrowheads). Together with the Sox10 labeling, these findings indicate that the residual Sox10-positive cells near the mutant brain lack the Nell2-positive OEC phenotype. L, N) UMAP representation of Schwann cell precursor (SCP)/glial populations present in both Gli3 WT and Gli3^Xt/Xt^ datasets. M, O) Feature plot showing expression of the olfactory ensheathing cell (OEC) marker Nell2 in both WT and KO datasets, almost no Nell2 expression was visualized in the Gli3^Xt/Xt^ dataset. P-Q) Heatmap of key markers for each glial population present in the Gli3 WT and Gli3^Xt/Xt^ datasets. R-S) Cell quantifications for each glial cell cluster present in both the Gli3 WT and KO, OECs were nearly absent in Gli3 KO, with a higher percentage of Schwann cells present compared to WT percentages. Br, brain; OE, olfactory epithelium; VNO, vomeronasal organ. Scale bars, 100 μm in overview images and 50 μm in enlarged images.

In both WT and Gli3^Xt/Xt^ datasets, we identified the major cell populations of the developing olfactory system (Fig. 1C,D′,E′), including respiratory epithelium (AP-2α (transcription factor AP-2 alpha)⁺, Zfp750 (zinc finger protein 750)^+^, Anxa8 (annexin A8)^+^), olfactory placodal stem cells (Sox2 (SRY-box transcription factor 2)⁺, Pax6 (paired box 6)⁺, Foxg1 (forkhead box G1)^+^, Sall1 (spalt like transcription factor 1)^+^), neuronal progenitors (Ascl1⁺, Hes5 (hes family bHLH transcription factor 5)^+^), immature neurons (Neurog1 (neurogenin 1)^+^, Neurod1 (neuronal differentiation 1)^+^), olfactory chemosensory neurons (Tubb3 (tubulin beta 3 class III)^+, Gfy^⁺), and Sox10⁺ neural crest-derived cells, including SCPs, SCs, OECs, and melanocytes.

Consistent with our previous histological observations (Taroc et al., 2020), the Gli3 KO dataset showed a marked reduction in neurogenic populations. Specifically, Sox2⁺ neural stem cells, Ascl1⁺ neuronal progenitors, immature neurons (Neurog1^+^, Neurod1^+^), and maturing chemosensory neurons (Tubb3+, Gfy+) were all reduced relative to WT (Fig. 1D′,E′). Analysis of cell distribution in the nasal area across genotypes confirmed a marked reduction in neural stem cells, neuronal progenitors, immature neurons, and neurons in the Gli3 KO dataset compared to WT (Fig. 1F,G).

### Aberrant development of the OECs after Gli3 LOF

Single-cell transcriptomic analysis identified four glial populations in wild-type samples: Schwann cell precursors (SCPs), immature Schwann cells (imSchs), Schwann cells (Schs), and olfactory ensheathing cells (OECs) (Fig. 1L). Wild-type OECs formed a distinct population (arrow; Fig. 1L,M) enriched for *Nell2* and other OEC-associated genes, including *Fabp7, Rgcc (regulator of cell cycle)*, *Alx3*, *Prss56 (serine protease 56)*, and *Vtn (vitronectin)* (Fig. 1M,P). In Gli3 KO, the OEC population was nearly absent, with only one cell classified as an OEC and little evidence of the coordinated OEC expression signature seen in the WT (Fig. 1N, O, Q).

OECs accounted for 40.4% of recovered WT glia but only 0.3% of Gli3 KO glia. Conversely, SCPs, imSchs, and Schs increased proportionally from 21.5%, 21.1%, and 17.0% in WT to 30.7%, 32.3%, and 36.6% in Gli3 KO, respectively (Fig. 1R,S). These findings indicate a pronounced depletion of transcriptionally defined OECs in Gli3 KO, with increased relative representation of Schwann-lineage populations. Consistent with these findings, immunostaining for Cdh6 and Nell2 at E14.5 in WT and Gli3 KO animals (Fig. 1J-K″) showed no detectable Nell2^+^ cells in the nose of the Gli3 KO (open arrowhead; Fig. 1K-K″), suggesting that Sox10⁺ cells in the Gli3 KO nasal region are either SCs or SCPs rather than differentiated OECs (Fig. 1B-B′,I-I‴).

### Gli3 loss of function does not affect terminal nerve neurogenesis

Gli3 loss compromises olfactory development but does not affect GnRH-1 neurogenesis (Taroc et al., 2020). We recently identified Prokr2 (prokineticin receptor 2) as a genetic entry point to trace olfactory pioneer neurons and the putative terminal nerve (TN), so we crossed Gli3^Xt/Xt^ mice with Prokr2Cre/tdTomato (Ai14-/-) reporter animals (Amato et al., 2024) to determine whether pioneer neurons or TN neurons are affected by the loss of Gli3. Double immunofluorescence for GnRH-1 and tdTomato in controls showed both GnRH-1 neurons and the TN (Fig. 2A-A⁗, arrowheads) to be well organized and highlighted the migratory path stretching from the vomeronasal organ (VNO) to the basal forebrain. In contrast, Gli3 KO embryos have TN neurons clustered near the VNO and intermingled with GnRH-1-positive neurons (Fig. 2B-B⁗, arrowheads), with only sparse Prokr2-traced fibers projecting towards the brain and forming a disorganized fibrocellular mass (Fig. 2B).

**Figure 2.**
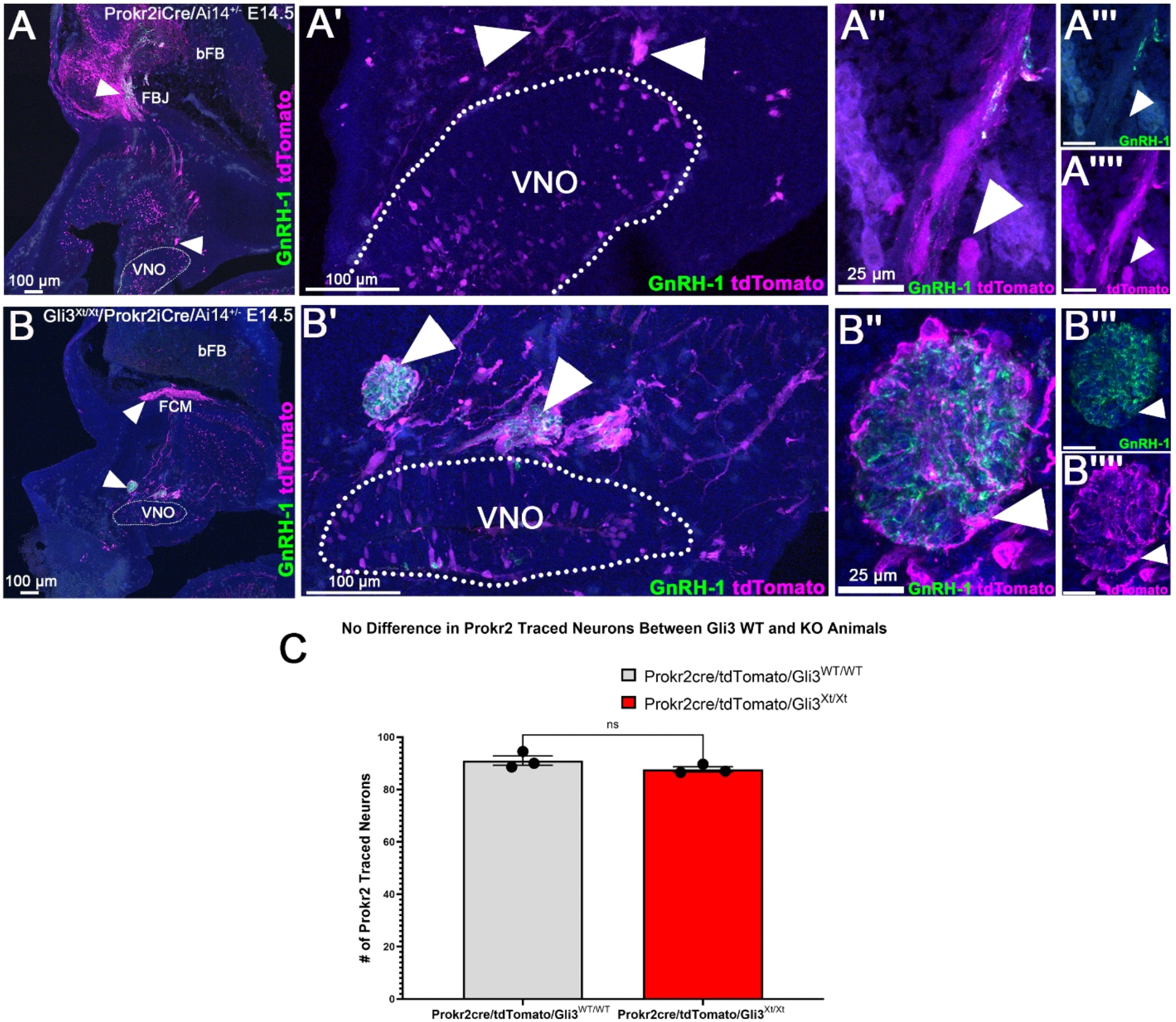
Terminal nerve neurons are misrouted in Gli3Xt/Xt mutants. (A–B⁗) Immunofluorescence for GnRH-1 (green) and Prokr2Cre-dependent tdTomato tracing (magenta) in E14.5 Prokr2Cre;Ai14;Gli3WT/WT control (A–A⁗) and Prokr2Cre;Ai14;Gli3Xt/Xt mutant (B–B⁗) embryos. (A, B) Low-magnification views of the head. In controls, GnRH-1 neurons and Prokr2-traced terminal nerve (TN) neurons migrate away from the vomeronasal organ (VNO; dotted outline) and enter the basal forebrain (bFB) at the forebrain junction (FBJ). In mutants, a large amount of tdTomato signal is present within the fibrocellular mass (FCM). (A′, B′) Higher-magnification views of the region around the VNO. In mutants, GnRH-1 neurons and Prokr2-traced TN neurons are densely packed into clusters next to the VNO. (A″, B″) High-magnification merged views, with GnRH-1 (A‴, B‴) and tdTomato (A⁗, B⁗) single channels. White arrowheads indicate Prokr2-traced cells. Nuclei are counterstained in blue. (C) Quantification of Prokr2-traced neurons in the migratory mass, showing no significant difference between genotypes. Bars show mean ± SEM; dots are individual embryos (n = 3 per genotype). ns, not significant (unpaired two-tailed t-test). Scale bars, 100 µm (A–B′); 25 µm (A″–B⁗).

However, despite the aberrant development, quantification of Prokr2-traced TN neurons along the migratory route showed no significant difference between control and mutant embryos (Fig. 2C). Thus, Prokr2-positive TN cells are produced in comparable numbers to controls in Gli3 KO mice, which is similar to what was previously reported for GnRH-1 neurons (Taroc et al., 2020).

### Gli3^Pdn/Pdn^ hypomorphs have reduced numbers of both neurons and OECs

Gli3^Pdn/Pdn^ mutant mice (Maekawa et al., 2005; Ueta et al., 2002) share several phenotypic traits with Gli3^Xt/Xt^ mutants, including extra toes, the absence of protruding olfactory bulbs, lack of olfactory connection to the brain, and formation of a tangled fibrocellular mass (Fotaki et al., 2011; Schimmang et al., 1992; Taroc et al., 2020; Wang et al., 2007).

To determine whether OEC development is affected in Gli3^Pdn/Pdn^ mutants as in Gli3 KO embryos, we quantified Sox10+ cells in the nasal region. Gli3^Pdn/Pdn^ mutants showed a significant reduction in Sox10-immunoreactive cells compared with controls (Fig. 3A-L), indicating a substantial, but incomplete, reduction in OECs. To assess how loss of Gli3 function affects the distribution of Sox10⁺ cells in the developing olfactory system, we quantified their density along the basal lamina of the OE and VNO (Fig. 3C-F′,J,K) as well as along axonal fibers near the VNO (Fig. 3E,F,L). In Gli3^Pdn/Pdn^ mutants, Sox10⁺ cell density along the OE basal lamina decreased from approximately 8.1 to 2.7 cells per 100 µm, a significant reduction of 67% relative to wild-type controls (Fig. 3J). Density was also significantly reduced along the VNO basal lamina and along axonal fibers near the VNO (Fig. 3K,L). However, immunostaining for Cdh6 and Nell2 indicates that in Gli3^Pdn/Pdn^ embryos, both SCP and mature OEC markers could be detected, suggesting that Gli3^Pdn/Pdn^ mutants still have properly specified OECs (Fig. 3G-H″). We previously found that, in mice with impaired olfactory neurogenesis, such as Ascl1KO mutants, the number of OECs in the nasal region correlates with the number of neurons. We quantified olfactory neurons to determine whether the reduction in OECs in Gli3Pdn/Pdn mutants also reflects impaired neurogenesis. HuC/D immunostaining revealed an approximately 55% reduction in neuronal numbers, closely paralleling the reduction in OECs (Fig. 3I,M).

**Figure 3.**
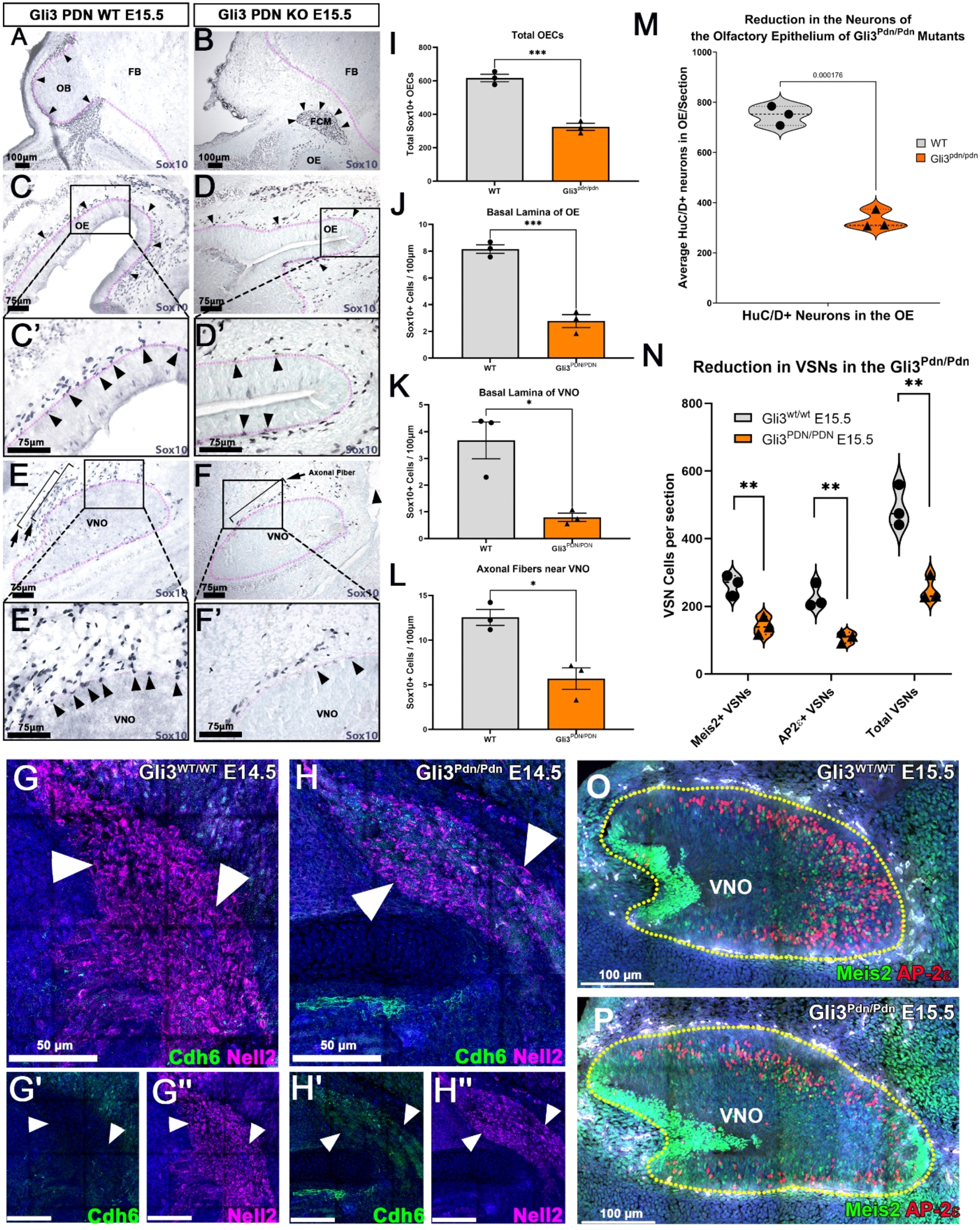
Gli3Pdn/Pdn mutants have fewer olfactory ensheathing cells and olfactory sensory neurons. (A–F′) Sox10 immunostaining in sagittal sections of E15.5 WT (A, C, C′, E, E′) and Gli3^Pdn/Pdn^ (B, D, D′, F, F′) embryos. (A, B) Sox10-positive olfactory ensheathing cells (OECs; arrowheads) are distributed around the olfactory bulb (OB) in WT embryos and are found within the fibrocellular mass (FCM) in mutants. (C–F′) Boxed regions in C–F are enlarged in C′–F′. Arrowheads indicate Sox10-positive cells along the basal lamina of the olfactory epithelium (OE; C–D′) and vomeronasal organ (VNO; E–F′). Brackets and arrows in E and F indicate axon bundles next to the VNO. Magenta dotted lines trace the epithelial boundaries. (G–H″) Immunofluorescence for Cdh6 (green) and Nell2 (magenta) in WT (G–G″) and mutant (H–H″) embryos at E14.5. Arrowheads indicate Nell2-positive regions near the OB in WT embryos and within the FCM in mutants. Merged images are shown in G and H, with Cdh6 (G′, H′) and Nell2 (G″, H″) single channels below. (I–L) Quantification at E15.5 of total Sox10-positive OECs (I) and of Sox10-positive cells per 100 µm along the OE basal lamina (J), the VNO basal lamina (K) and axon bundles near the VNO (L). (M) HuC/D-positive neurons per OE section at E15.5 (P = 0.000176). (N) Meis2-positive, AP-2ε-positive and total vomeronasal sensory neurons (VSNs) per VNO section at E15.5. Mutants have significantly fewer cells than WT in all measures in I–N. (O, P) Representative E15.5 VNO sections from WT (O) and mutant (P) embryos stained for Meis2 (green) and AP-2ε (red), which label apical and basal VSNs, respectively. Yellow dotted lines outline the vomeronasal epithelium. Nuclei are counterstained with DAPI (blue). Bars in I–L show mean ± SEM, and violin plots in M and N show the distribution with median and quartiles. Each point represents one embryo (n = 3 per genotype). *P < 0.05; **P < 0.01; ***P < 0.001 (unpaired two-tailed t-test). Scale bars, 100 µm (A, B, O, P); 75 µm (C–F′); 50 µm (G–H″). FB, forebrain.

Similarly, AP-2ε and Meis2 (Meis homeobox 2) immunostaining of the developing VNO revealed a reduction in neuronal number comparable to the reduction in OECs in the basal lamina and along the VNO axonal bundles (Fig. 3N-P).

Together, these findings indicate that reduced Gli3 activity impairs both olfactory and vomeronasal neurogenesis and reduces OEC numbers to a similar extent. Thus, unlike the near-complete loss of OECs observed in Gli3 KO embryos, which is disproportionate to the neurogenic defect, the Gli3^Pdn/Pdn^ phenotype more closely resembles that of Ascl1KO mutants (Taroc et al., 2020), in which OEC abundance scales with the size of the developing neuronal population.

### Reduced Gli3 expression disrupts olfactory bulb formation and olfactory innervation but only delays GnRH-1 neuronal migration

In a previous study, we observed that GnRH-1 neuronal migration can still occur without the formation of projecting olfactory bulbs (Taroc et al., 2017). Gli3^Pdn/Pdn^ mutants lack protruding OBs and olfactory connections (Fig. 4E-H′), but still exhibit AP-2ε-positive developing projection neurons (Feng et al., 2009), forming OB-like structures in the dorso-rostral telencephalon (Fig. 4F). As in Gli3 KO embryos, nasal chemosensory axons and glia accumulate in a fibrocellular mass (FCM) (Naruse et al., 1994) (Fig. 4H). To determine whether GnRH-1 neurons can enter the brain in Gli3 hypomorphs, we performed GnRH-1 immunohistochemistry on E15.5 control and Gli3^Pdn/Pdn^ embryos (Fig. 4A-B″). In controls, many GnRH-1 neurons were observed invading the brain. In Gli3^Pdn/Pdn^ mutants, however, a substantially larger number of GnRH-1 neurons remained within the FCM or positioned tangentially to the forebrain (Fig. 4B-C).

**Figure 4.**
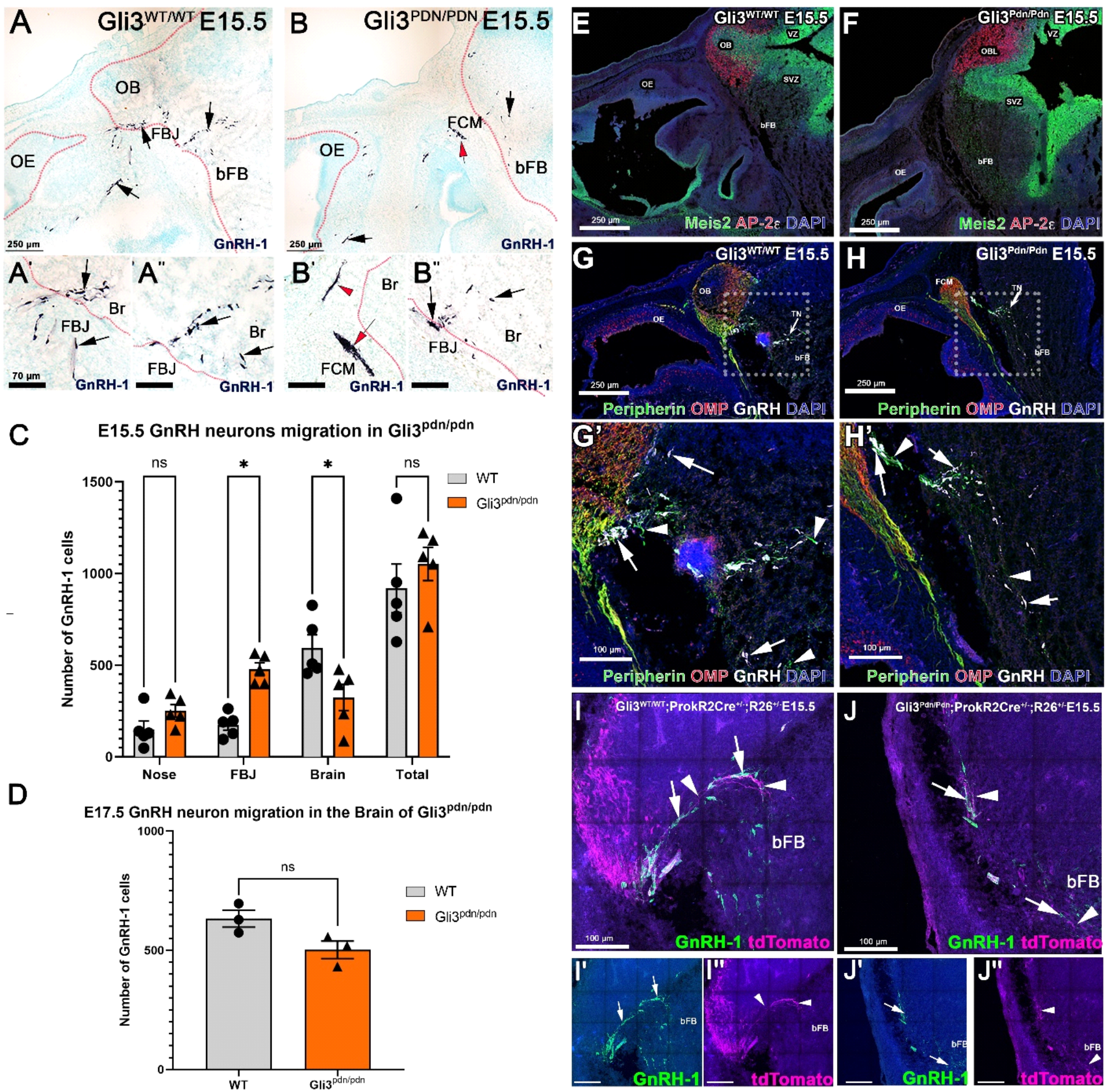
GnRH-1 neuronal migration into the brain is delayed in Gli3Pdn/Pdn mutants despite preserved association with terminal nerve fibers. (A–B″) GnRH-1 immunostaining in sagittal sections of E15.5 WT control (A–A″) and Gli3^Pdn/Pdn^ mutant (B–B″) embryos. In controls, GnRH-1 neurons (black arrows) migrate through the nasal compartment, cross the forebrain junction (FBJ) and enter the basal forebrain (bFB). In mutants, many GnRH-1 neurons accumulate within the fibrocellular mass (FCM) adjacent to the forebrain (red arrowheads), although some enter the brain (Br). Red dotted lines delineate the brain boundary and the olfactory epithelium (OE). (C) Quantification of GnRH-1 neurons in the nose, FBJ and brain, and in all three combined in total, at E15.5. Mutants have significantly more GnRH-1 neurons at the FBJ and fewer in the brain. GnRH-1 counts in the nose and total counts do not differ significantly. (D) Quantification of GnRH-1 neurons in the brain at E17.5, which does not differ significantly between genotypes. (E, F) Immunofluorescence for Meis2 (green) and AP-2ε (red) identifies the olfactory bulb (OB) in controls (E) and the non-protruding olfactory bulb-like structure (OBL) in mutants (F). (G–H′) Immunofluorescence for peripherin (green), olfactory marker protein (OMP; red) and GnRH-1 (white) in controls (G, G′) and mutants (H, H′). Dotted boxes in G and H are enlarged in G′ and H′. In both genotypes, GnRH-1 neurons (arrows) remain associated with peripherin-positive terminal nerve (TN) fibers (arrowheads) as they enter and course through the bFB. (I–J’’) Prokr2Cre-dependent tdTomato tracing labels terminal nerve neurons (magenta; arrowheads) associated with GnRH-1 neurons (green; arrows) within the bFB in controls (I–I’’) and mutants (J–J’’). Single-channel views are shown below the merged images. Fluorescent sections are counterstained with DAPI (blue). Bars show mean ± SEM; symbols represent individual embryos (n = 5 per genotype in C; n = 3 per genotype in D). *P < 0.05; ns, not significant (unpaired two-tailed t-test). Scale bars, 250 µm (A, B); 70 µm (A′– B″); 100 µm (I′, J′). VZ, ventricular zone; SVZ, subventricular zone.

Although most GnRH-1 neurons appeared stalled in the nasal compartment, some successfully reached and invaded the brain along OMP-non-immunoreactive/Peripherin-positive fibers (Fig. 4H,H′). Quantification at E15.5 confirmed that GnRH-1 neurons can invade the brain in Gli3^Pdn/Pdn^ mutants, though in reduced numbers compared with controls (Fig. 4C,E-H′). Notably, by E17.5 (Fig. 4D), the number of GnRH-1 neurons in the brain did not differ significantly between control and mutant animals. These observations, together with previous work (Naruse et al., 2010), support the interpretation that reduced Gli3 activity delays, rather than completely prevents, GnRH-1 neuronal migration. Moreover, these results confirm that, as in Arx-1 (aristaless related homeobox) null mice, the formation of protruding olfactory bulbs and olfactory connectivity to the brain are not necessary for GnRH-1 neuronal migration to the brain (Taroc et al., 2017).

To further visualize the migratory tract of GnRH-1 neurons relative to the TN scaffold, we combined Prokr2Cre lineage tracing with GnRH-1 immunofluorescence in control and Gli3^Pdn/Pdn^ mutants.

In control animals, Prokr2-traced TN neurons invaded the basal forebrain, with GnRH-1 neurons migrating in close association (Fig. 4I-I″). In Gli3^Pdn/Pdn^ embryos, Prokr2-traced neurons were found within the FCM alongside GnRH-1 neurons, and notably, additional Prokr2-positive fibers appeared to migrate around the FCM, apparently taking an alternative route toward the brain (Fig. 4J-J″). This altered pattern closely resembles the compensatory TN trajectories previously described in ARX1 null mutants, suggesting that the effects of partial Gli3 loss of function are largely secondary to OB malformation (Taroc et al., 2017).

### Single-cell analysis of Gli3^Pdn/Pdn^ mutants

To better understand how the Gli3^Pdn/Pdn^ mutation affects nasal cellular composition, we analyzed single-cell transcriptomic profiles at E14.5 using population annotations established for WT and Gli3^Xt/Xt^ samples (Fig. 1). Similar to control samples, the Gli3^Pdn/Pdn^ samples contained neural stem cells, neural progenitors, immature neurons, neurons, respiratory epithelial cells, and glial/melanocyte cells (Fig. 5A,B). Among the 1,198 recovered Gli3^Pdn/Pdn^ cells, respiratory epithelial cells accounted for 63%, followed by Sox10+ glial/melanocyte cells (18.1%), neural progenitors (7.4%), immature neurons (5.1%), neural stem cells (3.5%), and neurons (2.8%) (Fig. 5D). Marker expression supported the identification of the same major transcriptional compartments previously described in WT and Gli3 KO samples (Fig. 1C; Fig. 5C).

**Figure 5.**
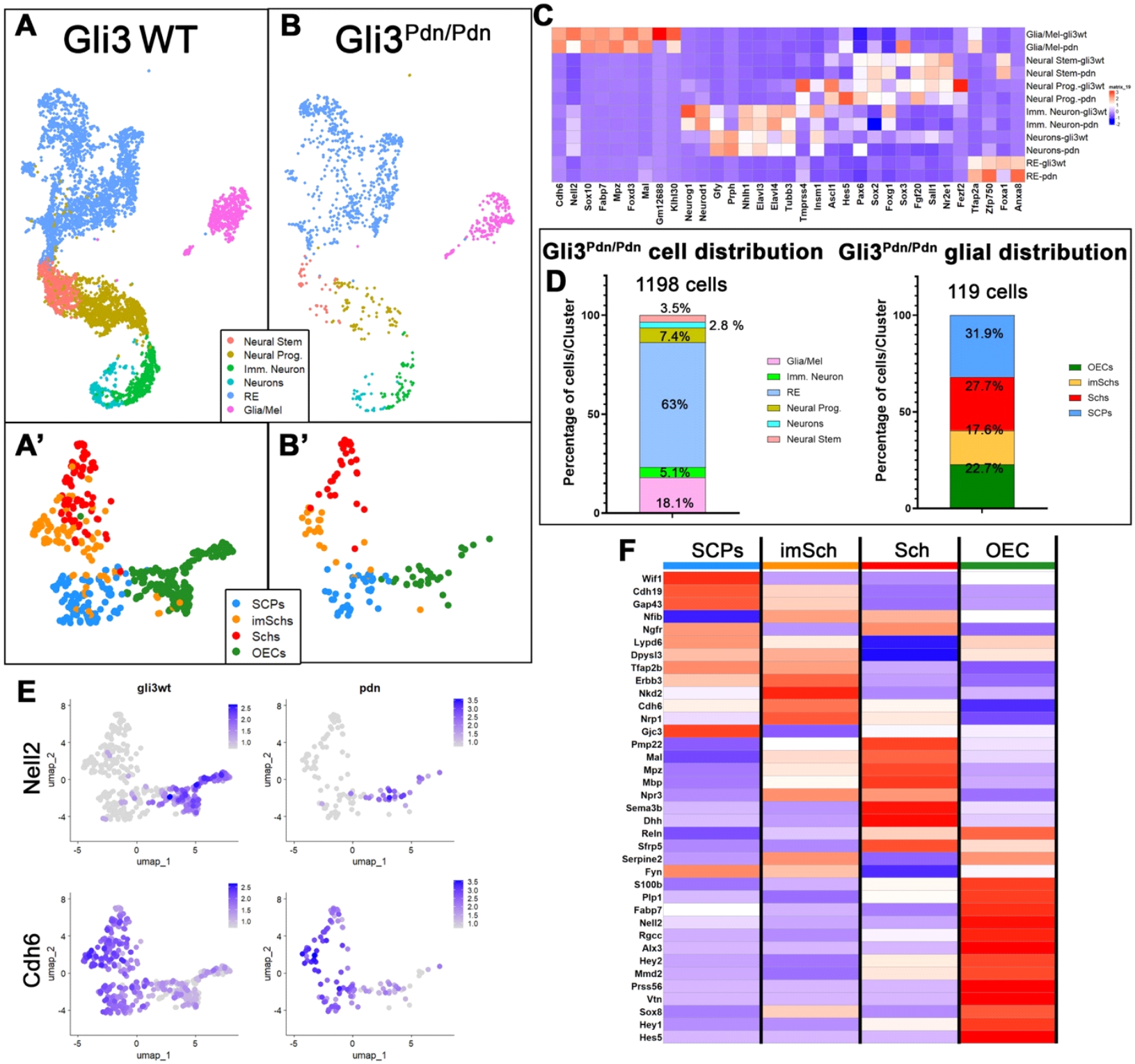
Single-cell transcriptomic analysis identifies distinct neuronal and glial populations in Gli3^Pdn/Pdn^ mutants. **A,B)** Genotype-separated UMAP plots of WT and Gli3^Pdn/Pdn^ cells, colored by population identity: neural stem cells, neural progenitors, immature neurons, neurons, respiratory epithelial cells (RE), and glial/melanocyte cells (Glia/Mel). Each point represents one cell. **A’B’:** Genotype-separated UMAP plots of glial subpopulations, colored by the indicated identities. **C:** Heatmap showing relative expression of selected population markers in WT and Gli3^Pdn/Pdn^ samples; warm and cool colors indicate higher and lower expression, respectively. **D:** Distribution of the 1,198 recovered Gli3^Pdn/Pdn^ cells among the major populations: RE, 63%; Glia/Mel, 18.1%; neural progenitors, 7.4%; immature neurons, 5.1%; neural stem cells, 3.5%; and neurons, 2.8%. The adjacent bar plot shows the composition of 119 mutant glial cells: Schwann cell precursors (SCPs), 31.9%; Schwann cells (Schs), 27.7%; immature Schwann cells (imSchs), 17.6%; and olfactory ensheathing cells (OECs), 22.7%. **E:** Feature plots showing *Nell2* and *Cdh6* expression within WT and mutant glial populations. Purple intensity indicates expression level, with separate scales shown for each plot. **F:** Heatmap of selected genes distinguishing Gli3^Pdn/Pdn^ glial subpopulations, including SCP-associated genes (*Wif1*, *Cdh19*, and *Gap43*), immature Schwann cell-associated genes (*Erbb3*, *Nkd2*, and *Nrp1*), Schwann cell-associated genes (*Pmp22*, *Mal*, *Mpz*, and *Mbp*), and OEC-enriched genes (*Reln*, *S100b*, *Fabp7*, *Nell2*, and *Prss56*). Percentages represent the composition of recovered cells within the indicated dataset or glial subset.

Subclustering of 119 Gli3^Pdn/Pdn^ glial cells (Fig. 5B′,D) identified SCPs, imSCs, SCs, and OECs. OECs comprised 22.7% of recovered mutant glial cells, compared with 40.4% in the previously described WT dataset (Fig. 1R). SCPs and Schwann cells accounted for 31.9% and 27.7%, respectively, compared with 21.5% and 17.0% in WT, whereas immature Schwann cells represented 17.6%, compared with 21.1% in WT. Thus, the Gli3^Pdn/Pdn^ glial compartment showed a lower proportion of OECs and a greater proportion of SCPs and Schwann cells. Despite this shift, the mutant glial populations retained distinct gene expression profiles (Fig. 5F). SCPs were enriched for *Wif1 (WNT inhibitory factor 1)*, *Cdh19 (cadherin 19)*, and *Gap43 (growth associated protein 43)*, whereas immature Schwann cells expressed *Erbb3*, *Nkd2 (naked cuticle homolog 2)*, and *Nrp1 (neuropilin 1)*. Schwann cells showed enrichment of myelination-associated genes, including *Pmp22 (peripheral myelin protein 22)*, *Mal*, *Mpz*, and *Mbp*, together with *Dhh (desert hedgehog)* and *Sema3b (semaphorin 3B)*. The OEC population retained a distinct transcriptional signature, including enrichment of *Reln*, *S100b (S100 calcium binding protein B)*, *Plp1 (proteolipid protein 1)*, *Fabp7*, *Nell2*, *Rgcc*, *Alx3*, and *Prss56*. Feature plots further illustrated the persistence of *Nell2*-expressing OECs in Gli3^Pdn/Pdn^ samples and the broader distribution of *Cdh6* expression across other glial populations (Fig. 5E).

The retention of a transcriptionally distinct OEC population in Gli3^Pdn/Pdn^ mutants contrasts with its near-complete absence in Gli3 KO samples (Fig. 1N,O,Q,S).

The accompanying neuronal reduction may also contribute to the OEC phenotype. Consistent with the relationship between neuronal and OEC deficits observed in Ascl1 mutants, a smaller neuronal population can still provide fewer axonal substrates and lower levels of neuron-derived signals supporting OEC development, expansion, or survival.

### Gli3 mutations induce transcriptional changes in both neuronal and glial populations

To characterize transcriptional changes across WT, Gli3 KO, and Gli3^Pdn/Pdn^ mutants, we performed differential gene expression analyses in neuronal (Fig. S1A-D) and Schwann cell precursor (SCP) lineage populations (Fig. S1E-K), comparing each mutant with WT controls.

In immature neurons, Gli3^Pdn/Pdn^ mutants showed changes in genes associated with cytoplasmic translation, ribosome assembly, tRNA processing, chromatin organization, and intracellular transport (Fig. S1A,B). Most of these genes were upregulated. By contrast, Gli3 KO immature neurons showed only upregulated genes under the applied thresholds, consistent with Gli3’s proposed role as a transcriptional repressor (Taroc et al., 2020). These genes were associated with responses to dietary excess and external stimuli, as well as regulation of cell adhesion.

In the broader neuronal population, both Gli3 mutants showed predominantly upregulated genes (Fig. S1C,D). Enrichment analyses highlighted neuronal and synaptic functions, including synaptic organization and signaling, as well as translation-related processes. These findings indicate that the remaining neurons undergo substantial transcriptional changes on top of their reduced representation.

Schwann lineage populations showed a contrasting pattern: Gli3 KO mutants generally had broader transcriptional changes than Gli3^Pdn/Pdn^ mutants (Fig. S1E-K). In SCPs and immature Schwann cells, both upregulated and downregulated genes were observed, with more extensive changes in Gli3 KO samples. The limited downregulated gene set in Gli3Pdn/Pdn immature Schwann cells included nucleolar proteins such as nucleophosmin 1 (Npm1) and Rps15a (ribosomal protein S15a), suggesting possible changes in ribosomal assembly/translation.

Across Schwann lineage populations, enrichment analyses repeatedly identified translation, ribosomal function, and protein synthesis, along with cell type-specific signaling and developmental processes.

OECs remained transcriptionally identifiable in Gli3^Pdn/Pdn^ mutants but showed changes relative to WT (Fig. S1I). Enriched categories included translation, regulation of protein kinase activity, and extracellular matrix-associated processes, suggesting that OEC identity was preserved alongside changes in molecular state. An equivalent analysis was not possible for Gli3 KO.

In Gli3^Pdn/Pdn^ Schwann cells, the transcriptional changes were limited and mainly involved ATP production through chemiosmotic coupling and DNA damage-responsive signaling. By contrast, Gli3Xt/Xt Schwann cells showed broader changes. Upregulated genes were associated with ATP production, gene expression regulation, and RNA processing, including mRNA splicing. Downregulated genes were enriched for cytoplasmic translation, translation initiation and elongation, and tRNA aminoacylation. Other enriched categories included ribonucleoprotein complex assembly and regulation of the intrinsic apoptotic response to DNA damage.

Overall, the Pdn mutation was associated with a relatively limited set of transcriptional changes, whereas the Xt mutation produced broader changes, particularly reduced expression of genes involved in the translational machinery.

### Wnt1Cre-mediated conditional ablation of Gli3 does not prevent OEC formation but affects GnRH-1 migration

#### In a previous study, we suggested that Gli3 acts as a transcriptional repressor in the developing olfactory system (Taroc et al., 2020). Moreover, immunodetection suggested that it is mostly expressed in placodal Hes1+ (Hes family bHLH transcription factor 1) stem cells

Analysis of mRNA expression in WT animals confirmed that Gli3 is expressed in Hes1+ stem cells and neuronal progenitor cells of the respiratory epithelium (Fig. 6A-B). Notably, Gli3 mRNA was also detected in glial clusters. Subclustering revealed higher expression in SCPs and imSCs, with variable levels across SCs and OECs, suggesting a potential cell-autonomous role in establishing the glial lineage (Fig. 6B-D). Immunolabelling for anti-Gli3 confirmed detectable Gli3 in OECs around the OB (Fig. 6D″).

**Figure 6.**
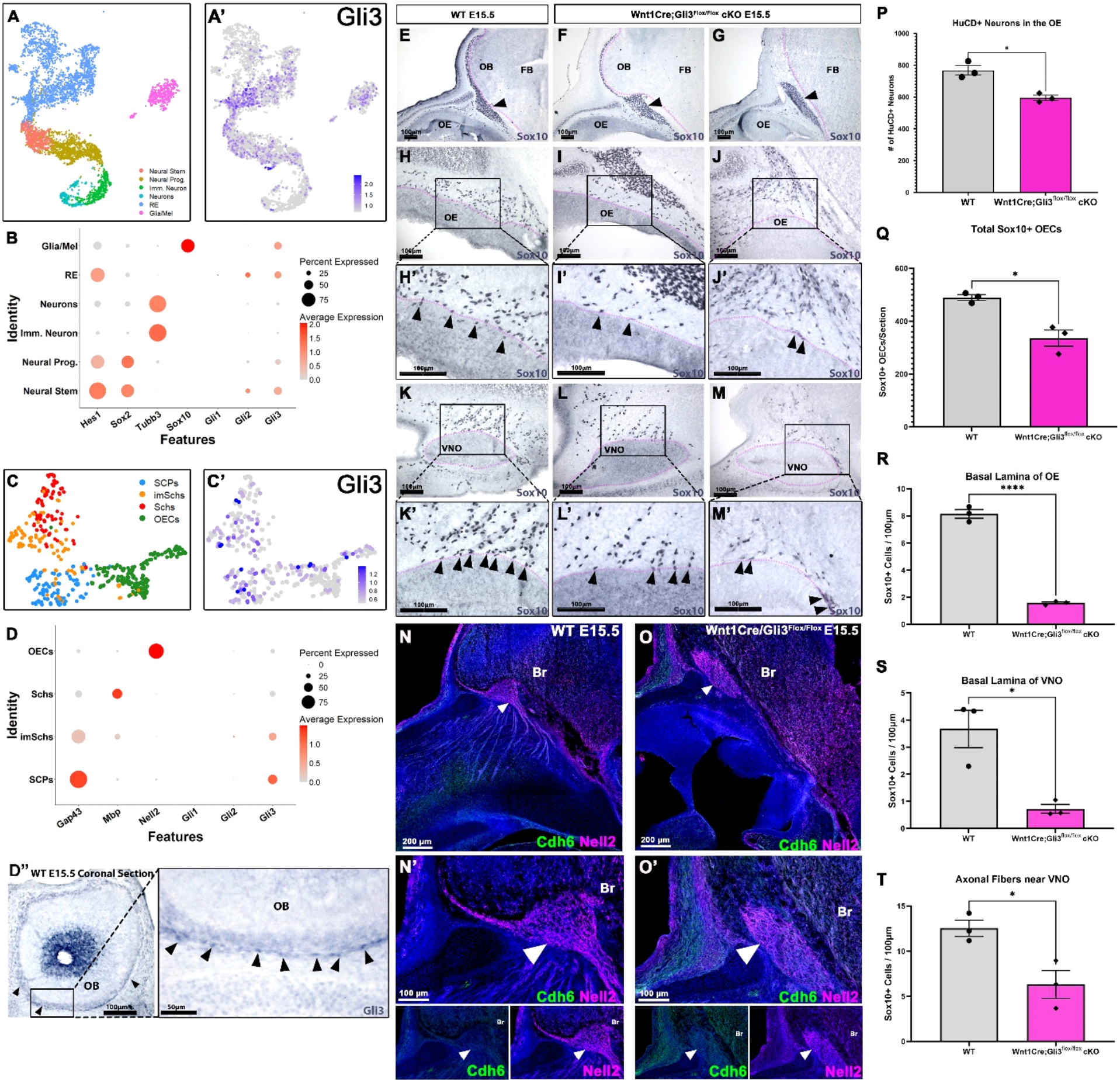
Wnt1Cre-mediated deletion of Gli3 reduces olfactory ensheathing cell and olfactory sensory neuron numbers. (A, A′) UMAP of single-cell RNA-sequencing data showing the major cell populations (A) and the distribution of Gli3 transcripts (A′). Gli3 is expressed in the respiratory epithelium (RE), neural stem cells, neural progenitors and the glial/melanocytic cluster. (B) Dot plot of selected lineage markers and Gli family genes across the populations in A. Gli1, a transcriptional readout of Hedgehog pathway activation, is not detected. (C, C′) UMAP of glial subclusters showing Schwann cell precursors (SCPs), immature Schwann cells (imSchs), Schwann cells (Schs) and olfactory ensheathing cells (OECs), with Gli3 expression overlaid in C′. OECs show variable Gli3 expression. (D) Dot plot of the lineage markers Gap43 (SCPs), Mbp (Schs) and Nell2 (OECs), and of Gli family genes, across glial subclusters. In B and D, dot size indicates the percentage of cells expressing each gene, and color indicates average expression. (D″) Gli3 immunostaining in a coronal section of an E15.5 WT embryo, showing Gli3-positive OECs around the olfactory bulb (OB; arrowheads); the boxed region is enlarged at right. (E–G) Sox10 immunostaining in sagittal sections of E15.5 WT (E) and Wnt1Cre;Gli3fl/fl conditional knockout (cKO) embryos with (F) and without (G) a protruding OB. Arrowheads mark Sox10-positive cells at the forebrain junction, where olfactory projections approach the forebrain (FB). (H–J′) Sox10 immunostaining along the olfactory epithelium (OE) in WT (H, H′) and cKO (I–J′) embryos. (K–M′) Sox10 immunostaining around the vomeronasal organ (VNO) in WT (K, K′) and cKO (L–M′) embryos. Primed panels show higher-magnification views of the boxed regions. Magenta dotted lines trace the epithelial boundaries, and black arrowheads indicate Sox10-positive cells adjacent to the basal lamina. (N–O′) Immunofluorescence for Cdh6 (green) and Nell2 (magenta) in E15.5 WT (N, N′) and cKO (O, O′) embryos. White arrowheads mark the region where olfactory projections approach the brain (Br). Single-channel views are shown below N′ and O′. Nuclei are counterstained in blue. (P–T) Quantification in WT and cKO embryos of HuC/D-positive neurons in the OE (P), total Sox10-positive OECs per section (Q), and Sox10-positive cells per 100 µm along the basal lamina of the OE (R), the basal lamina of the VNO (S) and axonal fibers near the VNO (T). cKO embryos had significantly fewer cells than WT in every measure. Bars show mean ± SEM; dots are individual embryos (n = 3 per genotype). *P < 0.05; ****P < 0.0001 (unpaired two-tailed t-test). Scale bars, 50 µm (D″, enlarged view); 100 µm (D″ overview, E–M′, N′, O′); 200 µm (N, O).

Gli3 loss of function (LOF) compromises the development of several neural crest derivatives, including melanocytes (Ahn and Joyner, 2004; Asher et al., 1996; Baxter et al., 2004; Jeong et al., 2004; Matera et al., 2008; Motohashi et al., 1994; Vortkamp et al., 1991). To determine whether the near-complete absence of OECs in Gli3 KO embryos reflects a cell-autonomous requirement for Gli3 in enabling differentiation, we used Wnt1Cre2 mice (Lewis et al., 2013) to generate neural crest Gli3 conditional knockouts (cKOs). Notably, Wnt1Cre and Wnt1Cre2, as also reported for other presumptive neural crest-specific Cre lines, also recombine in subsets of cells contributing to the developing chemosensory epithelia as well as in the developing brain (Forni et al., 2011; Katoh et al., 2011; Murdoch et al., 2012; Taroc et al., 2025). Consistent with this, in the cKOs we observed variable defects in olfactory bulb formation (Fig. 6E-G); in some animals, the OBs did not protrude (Fig. 6G). The OB defects were associated with pronounced FCM formation anterior to the brain (Fig. 6G). However, despite variable dysmorphisms, Sox10+ OECs were present in all the analyzed embryos, in the nasal area and along olfactory and vomeronasal fibers projecting to the brain (Fig. 6F-M′). Moreover, Nell2 immunolabelling showed expression of this differentiation marker, indicating that Gli3 deletion using Wnt1Cre2 does not prevent OEC differentiation (Fig. 6O,O′). However, in Gli3cKO mice, the average number of Sox10⁺ cells/section was significantly reduced (Fig. 6Q). Sox10+ cell density was significantly reduced along the basal lamina of the OE and VNO (Fig. 6R,S) and along the axonal bundles (Fig. 6T). Although we observed a severe reduction resembling the Gli3^Pdn/Pdn^, the conditional KO did not mimic the complete lack of OECs seen in the KO. Notably, as for the other Gli3 mutants, the cKOs also showed a reduction in HuC/D neurons in the olfactory epithelium (Fig. 6P). The olfactory neuronal defects could result from Wnt1Cre-mediated recombination in progenitors contributing to the olfactory chemosensory epithelia, from olfactory bulb defects, or indirectly from changes in the nasal mesenchyme (Taroc et al., 2025).

Because we found defects in the OECs of these mutants, we tested whether these could affect GnRH-1 neuronal migration. Quantification of GnRH-1 neuronal numbers (Fig. 7) and distribution revealed a similar total number of GnRH-1 neurons across controls and cKOs; however, a reduced number of GnRH-1 neurons in the brain at this stage suggested a partial impairment in GnRH-1 neuronal migration (Fig. 7E).

**Figure 7.**
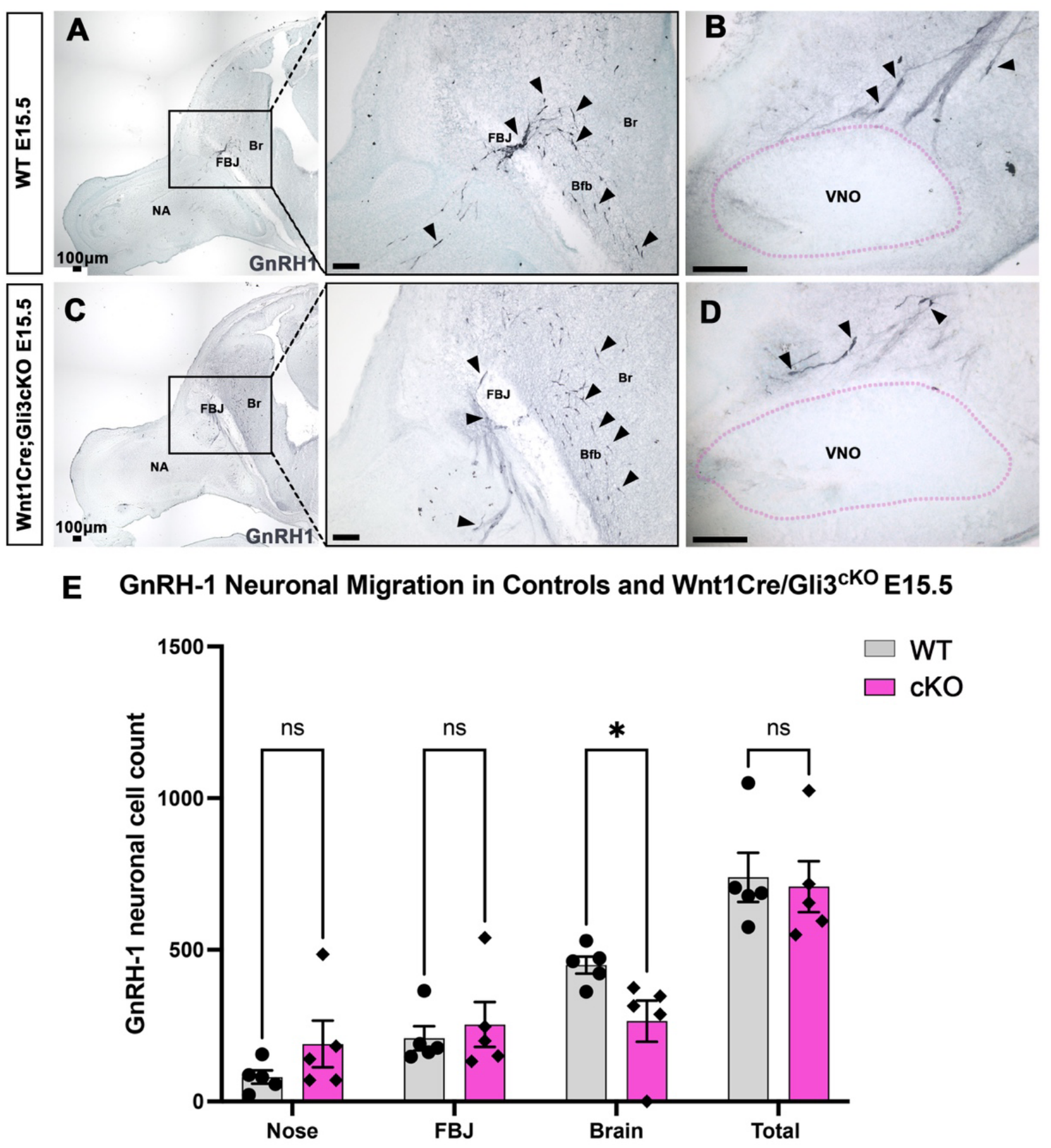
Wnt1Cre-mediated deletion of Gli3 reduces the number of GnRH-1 neurons that reach the brain by E15.5. (A, D) GnRH-1 immunostaining in parasagittal sections of E15.5 WT control (A) and Wnt1Cre;Gli3^fl/fl^ conditional knockout (cKO; B) embryos, showing the distribution of migrating GnRH-1 neurons along the nasal-to-forebrain migratory route. (A, C) Low-magnification views of the head; boxed regions are enlarged. GnRH-1-positive neurons at the forebrain junction (FBJ) and in the basal forebrain (Bfb) and brain (Br). (B,D) GnRH-1-positive neurons next to the vomeronasal organ (VNO; dotted outline). Arrowheads indicate GnRH-1-positive neurons. (E) Quantification of GnRH-1 neurons in the nose, at the FBJ and within the brain, with total counts summed across the three compartments. cKO embryos had significantly fewer GnRH-1 neurons in the brain than WT controls. Counts in the nose and at the FBJ, as well as total counts, did not differ significantly between genotypes. Bars show mean ± SEM; each symbol represents one embryo (n = 5 per genotype). *P < 0.05; ns, not significant (unpaired two-tailed t-test). Scale bars, 100 µm. NA, nasal area.

### Gli3 loss alters neuronal and glial transcriptional programs

Broad differential gene expression analysis showed that neurons and glia in Gli3^Xt/Xt^ embryos undergo extensive transcriptional changes (Fig. 8). To better understand the changes occurring between neuronal and glial populations, we analyzed the most differentially expressed genes in these populations. In the few olfactory neurons that formed in Gli3 KO embryos, a markedly altered transcriptional profile was acquired, with changes in genes associated with neuronal specification and axonal function and guidance, including Phox2b (paired like homeobox 2B), Phox2a (paired like homeobox 2A), Hand2 (heart and neural crest derivatives expressed 2), Tlx2 (T cell leukemia homeobox 2), Hmx2 (H6 family homeobox 2), Nefl (neurofilament light chain), Nefm (neurofilament medium chain), Unc5c (unc-5 netrin receptor C), Slit3 (slit guidance ligand 3), Sema6d (semaphorin 6D), Cdh6, and L1cam (L1 cell adhesion molecule) (Fig. 8A).

**Figure 8.**
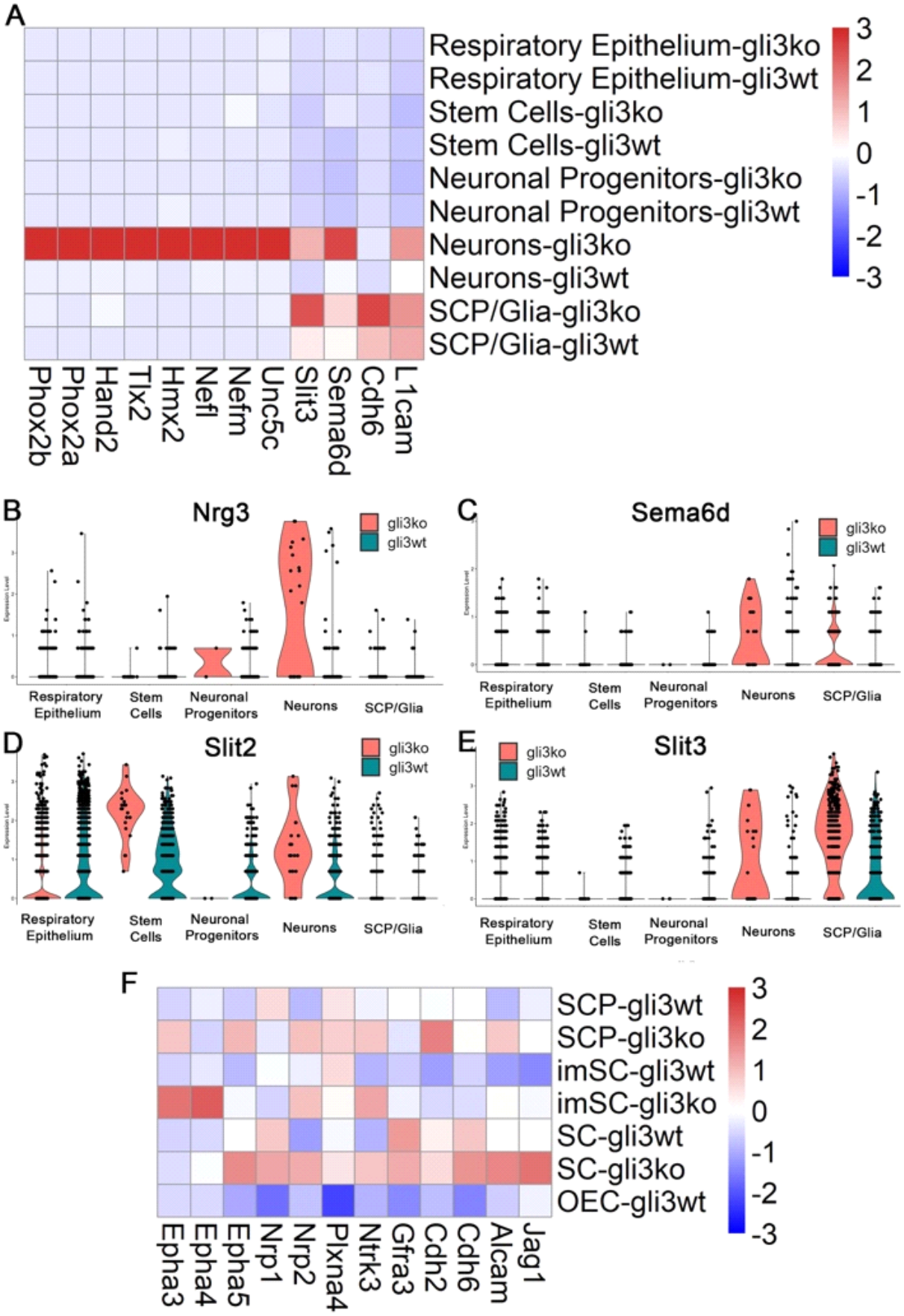
Gli3 loss alters the expression of neuronal identity, axon guidance, and glial signaling genes. (A) Heatmap showing relative expression of selected neuronal identity and differentiation genes (*Phox2b, Phox2a, Hand2, Tlx2, Hmx2, Nefl,* and *Nefm*) and guidance and adhesion molecules (*Unc5c, Slit3, Sema6d, Cdh6,* and *L1cam*) across respiratory epithelium, stem cells, neuronal progenitors, neurons, and Schwann cell precursor/glial populations (SCP/Glia) from wild-type (gli3wt) and Gli3^Xt/Xt^ knockout (gli3ko) samples. (B-E) Violin plots showing the distributions of *Nrg3* (B), *Sema6d*(C), *Slit2* (D), and *Slit3* (E) expression across the indicated cell populations. Salmon and teal colors indicate Gli3-knockout and wild-type cells, respectively; black dots represent individual cells. (F) Heatmap showing relative expression of selected guidance receptors, adhesion molecules, and signaling components (*Epha3, Epha4, Epha5, Nrp1, Nrp2, Plxna4, Ntrk3, Gfra3, Cdh2, Cdh6, Alcam,* and *Jag1*) in Schwann cell precursors (SCP), immature Schwann cells (imSC), Schwann cells (SC), and olfactory ensheathing cells (OEC). Only wild-type OECs are represented. Heatmap colors indicate scaled expression, with blue and red denoting lower and higher relative expression, respectively.

Gli3 KO neurons also showed substantial changes in inductive-signal expression that can modify the local axonal environment. Most notably, the proportion of neurons expressing Nrg3 increased from 2.8% in WT embryos to 54.5% in Gli3 KO embryos (Fig. 8B; Fig. 9B).

**Figure 9.**
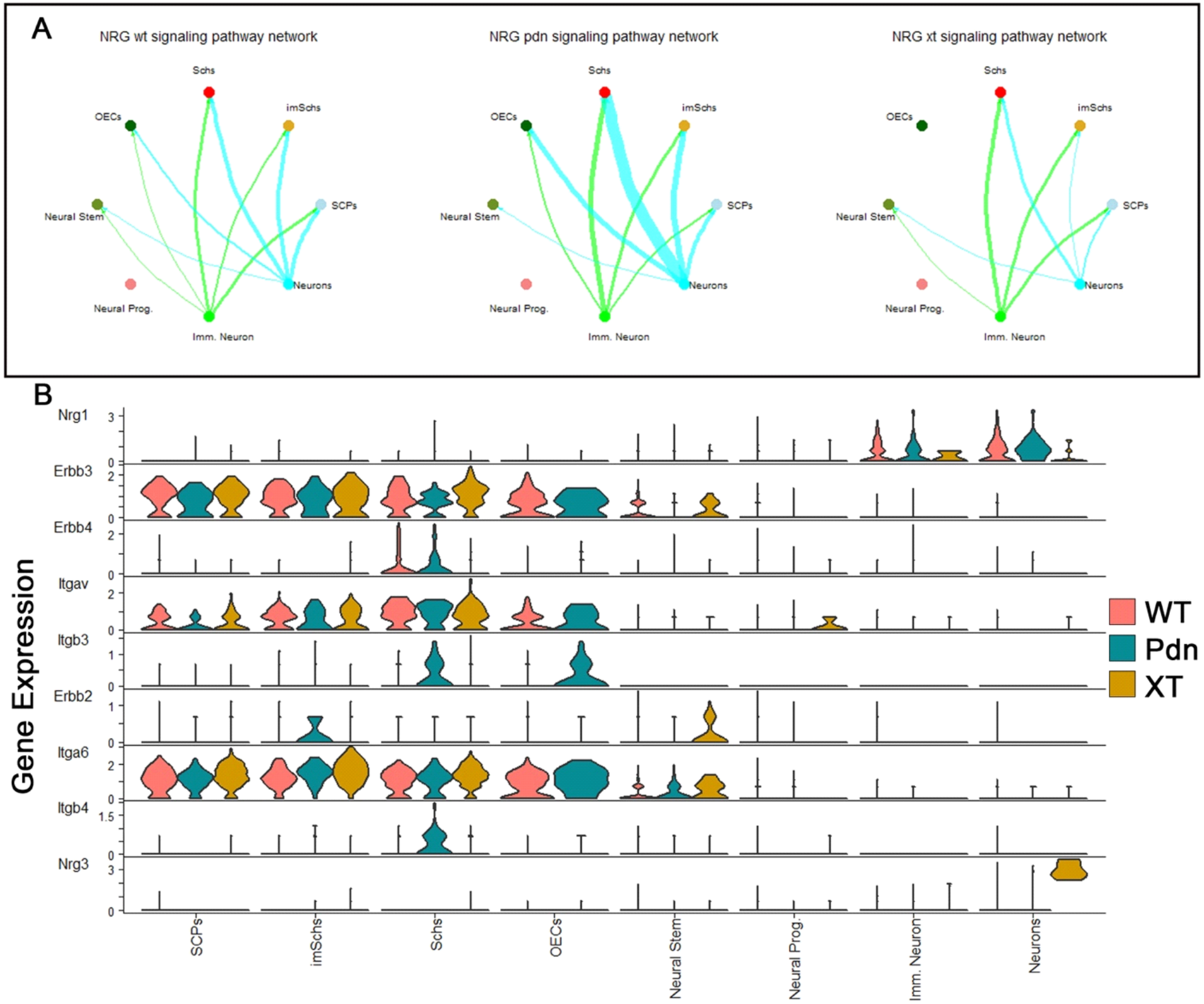
Predicted neuregulin signaling networks and expression of neuregulin ligands, receptors and integrin subunits in WT, Pdn and Xt. **(A)** Inferred neuregulin (NRG) signaling networks across the indicated cell populations in WT (left), Pdn (middle) and Xt (right). Nodes represent cell populations. Directed edges indicate predicted communication from source to target populations; edge color identifies the source population, and edge thickness represents inferred interaction strength. Network connections represent computationally inferred signaling based on gene expression. (B) Violin plots showing expression distributions of *Nrg1, Erbb3, Erbb4, Itgav, Itgb3, Erbb2, Itga6, Itgb4 and Nrg3* across cell populations, grouped by genotype: WT (coral), Pdn (teal) and Xt (mustard). Violin width indicates the density of cells at each expression level. SCPs, Schwann cell precursors; imSchs, immature Schwann cells; Schs, Schwann cells; OECs, olfactory ensheathing cells; Neural Stem, neural stem cells; Neural Prog., neural progenitors; Imm. Neuron, immature neurons.

Expression of the axon-guidance signals Slit2 (slit guidance ligand 2), Slit3, and Sema6d was also significantly increased (Fig. 8C-E).

In parallel, the Gli3 KO glial lineage showed extensive changes in genes that mediate communication with developing neurons and axons. These included the axon-guidance receptors Epha3 (EPH receptor A3), Epha4 (EPH receptor A4), Epha5 (EPH receptor A5), Nrp1, Nrp2 (neuropilin 2), and Plxna4 (plexin A4); the trophic receptors Ntrk3 (neurotrophic receptor tyrosine kinase 3) and Gfra3 (GDNF family receptor alpha 3); and the cell-contact molecules Cdh2 (cadherin 2), Cdh6, Alcam (activated leukocyte cell adhesion molecule), and Jag1 (jagged canonical Notch ligand 1) (Fig. 8F). Together with remodeling of integrin and extracellular-matrix components, these changes suggest that the signaling interface between neurons and developing glia is altered in Gli3-null embryos and that abnormal neuronal and axonal cues may contribute to the glial phenotype.

Together, these data indicate that the loss of OECs after Gli3 deletion cannot be explained, transcriptionally, by the loss of a single neuron-derived trophic factor. Rather, Gli3 loss profoundly alters neuronal number, transcriptome, identity, and inductive signaling.

### Gli3 mutations reshape predicted intercellular communication and neuron-glia signaling

To investigate how Gli3 mutations affect the signaling environment of the developing olfactory system, we compared cell populations and inferred intercellular communication (CellChat) among WT, Pdn, and Xt datasets (Fig. S2). Given the altered representation of neural and glial populations, we first assessed overall communication networks to explore potential changes in neuronal signals to peripheral glia. Interestingly, despite the reduced representation of neural populations, Pdn exhibited the highest number of inferred interactions and the greatest aggregate interaction strength. Pdn contained 3,398 predicted interactions, compared with 3,130 in WT and 1,436 in Xt. Aggregate interaction strength increased from 70.172 in WT to 126.480 in Pdn, whereas Xt exhibited a value of 73.131 (Fig. S2B). Thus, Pdn showed an approximately 80% increase in aggregate interaction strength relative to WT. In contrast, Xt displayed approximately 54% fewer inferred interactions while retaining a similar aggregate interaction strength.

CellChat functional similarity analysis between genotypes revealed distinct changes in signaling-network organization. UMAP clustering of the signaling pathways indicates relatedness, and the distance of a pathway between genotypes indicates functional change, with greater distances indicating larger changes. In WT-Pdn, differences were most pronounced for EPHB, WNT, PROS, GAP, and FN1 pathways (Fig. S2D). Pdn-Xt comparisons identified prominent differences in COLLAGEN, SEMA3, EPHA, SEMA6, and NCAM pathways (Fig. S2E), whereas WT-Xt differences were dominated by CDH, GAP, LAMININ, NOTCH, and PTPR signaling (Fig. S2C).

Next, to understand the specific changes that might be occurring during OEC and Schwann cell differentiation, we focused on ligand-receptor comparisons between the neural population sources and specifically SCPs as the target (Fig. S3). Across each genotypic comparison we observed notable increases and decreases in signaling across the cell types indicating selective reorganization of predicted communication networks involving adhesion, extracellular matrix, guidance, and developmental signaling pathways.

Within this broader reorganization, NRG signaling showed distinct patterns of predicted neuron-glia communication (Fig. 9). In WT, neurons and immature neurons were connected to Schwann cell precursors (SCPs), immature Schwann cells, Schwann cells, and olfactory ensheathing cells (OECs) (Fig. 9A). These connections were retained in Pdn, with prominent predicted signaling from neurons to Schwann cells. In Xt, connections with SCPs and Schwann cell populations remained detectable, whereas predicted NRG interactions with OECs were absent. Notably, while the strength of the connections (thickness of the line) between neurons and SCPs remained similar between the WT and Pdn, it was markedly weaker in Xt (Fig. 9A).

Notably, the signaling strength from the neurons to Schwann cells, OECs, and immature Schwann cells increased in the Pdn compared to both WT and Xt (Fig. 9A).

### Gli3 mutations differentially alter neuronal neuregulin signaling to peripheral glia

Ligand expression analysis (Fig. 9B) revealed a corresponding change in neuronal neuregulin profiles. *Nrg1* expression was evident in WT and Pdn neurons and immature neurons but was markedly reduced in the corresponding Xt populations. Conversely, *Nrg3* expression was prominent in Xt neurons while remaining sparse in WT and Pdn. Glial receptor profiles also differed: *Erbb3* expression was maintained in SCPs and immature Schwann cells across genotypes and was detectable in WT and Pdn OECs, whereas *Erbb4 (erb-b2 receptor tyrosine kinase 4)* expression was most evident in WT and Pdn Schwann cells. Pdn Schwann cells additionally exhibited conspicuous *Itgb3 (integrin subunit beta 3)* and *Itgb4 (integrin subunit beta 4)* expression, with *Itgb3* also evident in Pdn OECs.

Together, these analyses reveal distinct changes in predicted intercellular communication associated with Gli3 mutations. The altered neuronal *Nrg1/Nrg3* expression profile and absence of inferred NRG connections with OECs in Xt identify neuregulin signaling as a candidate component of the disrupted neuron-glia signaling environment.

### Nrg1 loss disrupts OEC development and GnRH-1 neuronal migration

To test whether NRG1-ErbB2/3 signaling is necessary for OEC development, we analyzed Nrg1 KO embryos. Immunostaining for Sox10 and Nell2 revealed a dramatic reduction in glial cells in the nasal region (Fig. 10F,L,N-R); however, the remaining cells at the forebrain junction appeared capable of expressing Nell2, indicating OEC maturation.

**Figure 10.**
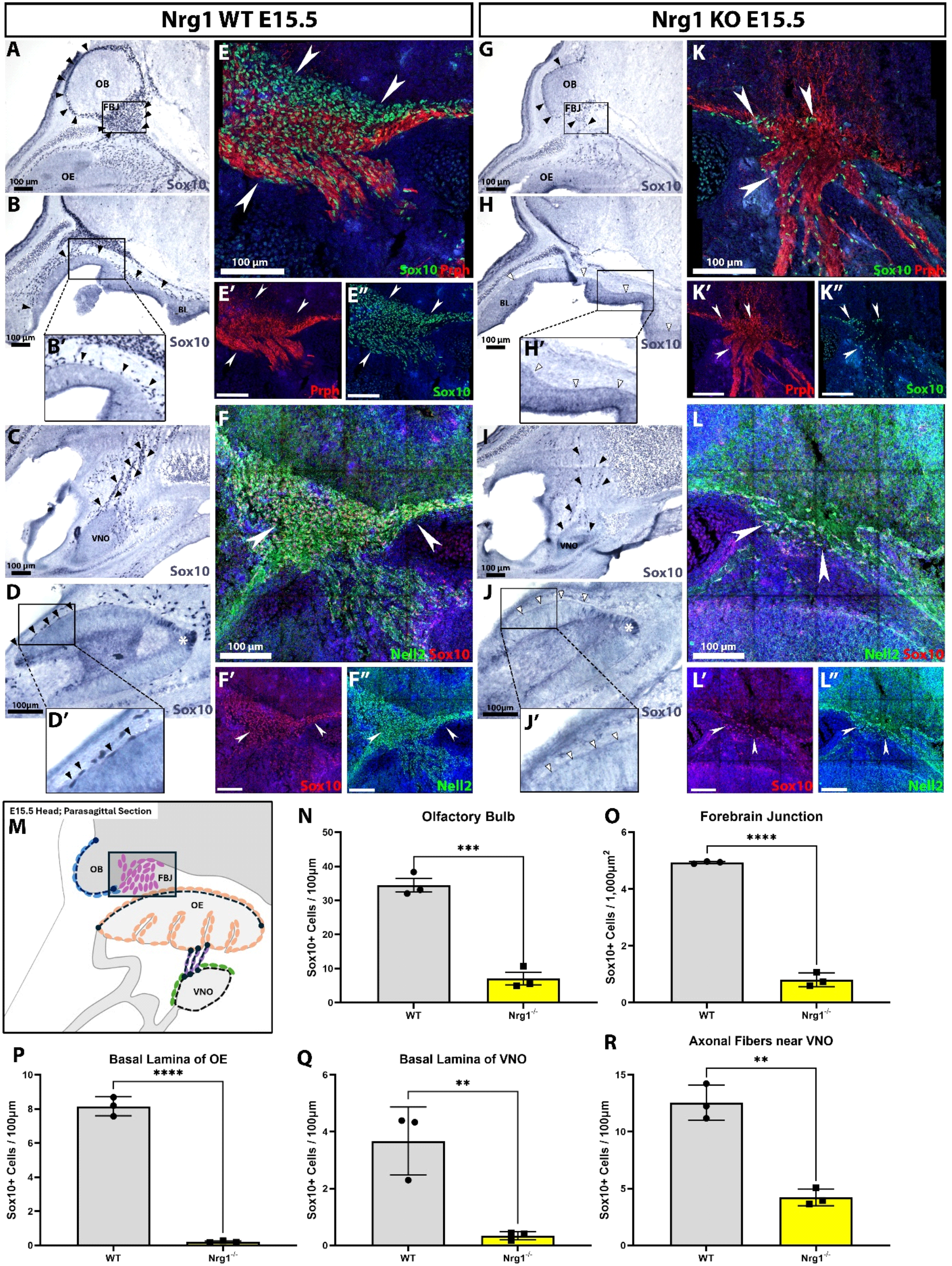
Nrg1 loss reduces Sox10-positive glial cells in the developing olfactory system. (A–D, G–J) Sox10 immunostaining (NiDAB) in parasagittal sections of E15.5 WT (A–D) and Nrg1 KO (G–J) embryos. (A, G) Sox10-positive cells along the olfactory bulb (OB) surface and at the forebrain junction (FBJ; boxed regions). (B, H) Sox10-positive cells along the basal lamina (BL) of the olfactory epithelium (OE); boxed regions are enlarged in B′ and H′. (C, I) Sox10-positive cells associated with axonal fibers emerging from the vomeronasal organ (VNO). (D, J) Sox10-positive cells along the basal lamina of the VNO; boxed regions are enlarged in D′ and J′. White asterisk in D, J indicates the Bowman’s glands (BG). Filled arrowheads indicate Sox10-positive cells; open arrowheads indicate regions with few or no labeled cells in KO sections. (E, K) Immunofluorescence for Sox10 (green) and peripherin (Prph; red) at the FBJ shows fewer Sox10-positive cells associated with Prph-positive olfactory axons in KO embryos; (E′, K′) Prph and (E″, K″) Sox10 single channels of corresponding images with merged channels. (F, L) Immunofluorescence for Sox10 (red) and Nell2 (green) at the FBJ; (F′, L′) Sox10 and (F″, L″) Nell2 single channels of corresponding images with merged channels. White arrowheads indicate Sox10-positive cells. Nuclei are counterstained in blue. (M) Schematic of an E15.5 parasagittal head section showing the regions analyzed: OB surface (blue), FBJ (magenta), OE basal lamina (orange), VNO basal lamina (green), and axonal fibers near the VNO (purple). (N–R) Quantification of Sox10-positive cells along the OB surface, per 100 µm (N); within the FBJ, per 1,000 µm² (O); along the OE basal lamina, per 100 µm (P); along the VNO basal lamina, per 100 µm (Q); and along axonal fibers near the VNO, per 100 µm (R). Nrg1 KO embryos show significant reductions in all five regions. Bars show mean ± SEM; dots are individual embryos (n = 3 per genotype). **P < 0.01; ***P < 0.001; ****P < 0.0001 (Unpaired two-tailed t-test) Scale bars, 100 µm.

At E15.5, *Nrg1* knockout embryos showed a marked reduction in Sox10⁺ cells along the developing olfactory pathway (Fig. 10). In wild-type embryos, Sox10⁺ cells lined the olfactory bulb surface and were densely associated with peripherin-positive nerve bundles at the forebrain junction (Fig. 10A,E-E″). Peripherin-positive bundles projecting to the brain were still evident in knockout embryos; however, only a few Sox10⁺ cells were associated with them (Fig. 10G,K-K″). Quantification showed an approximately 80% reduction in Sox10⁺ cell density at both the olfactory bulb surface and the forebrain junction (Fig. 10N,O). Notably, as in the Gli3 mutants, the largest reduction occurred along the basal lamina of the olfactory epithelium, where Sox10⁺ cells were nearly absent in knockout embryos (Fig. 10B,B′,H,H′,P).

Peripherin immunostaining showed that TN fibers could still reach and invade the brain; however, immunostaining against GnRH-1 showed that GnRH-1 neuronal migration is severely impaired in Nrg1 KO mice, with massive clustering in the nose and very few GnRH-1 cells migrating into the brain (Fig. 11). Quantification also revealed a significant reduction in total GnRH-1 neuronal numbers in Nrg1 KO embryos (Fig. 11E). These data suggest that NRG1 signaling affects OEC development and GnRH-1 neuronal migration and may also influence GnRH-1 neuronal number.

**Figure 11.**
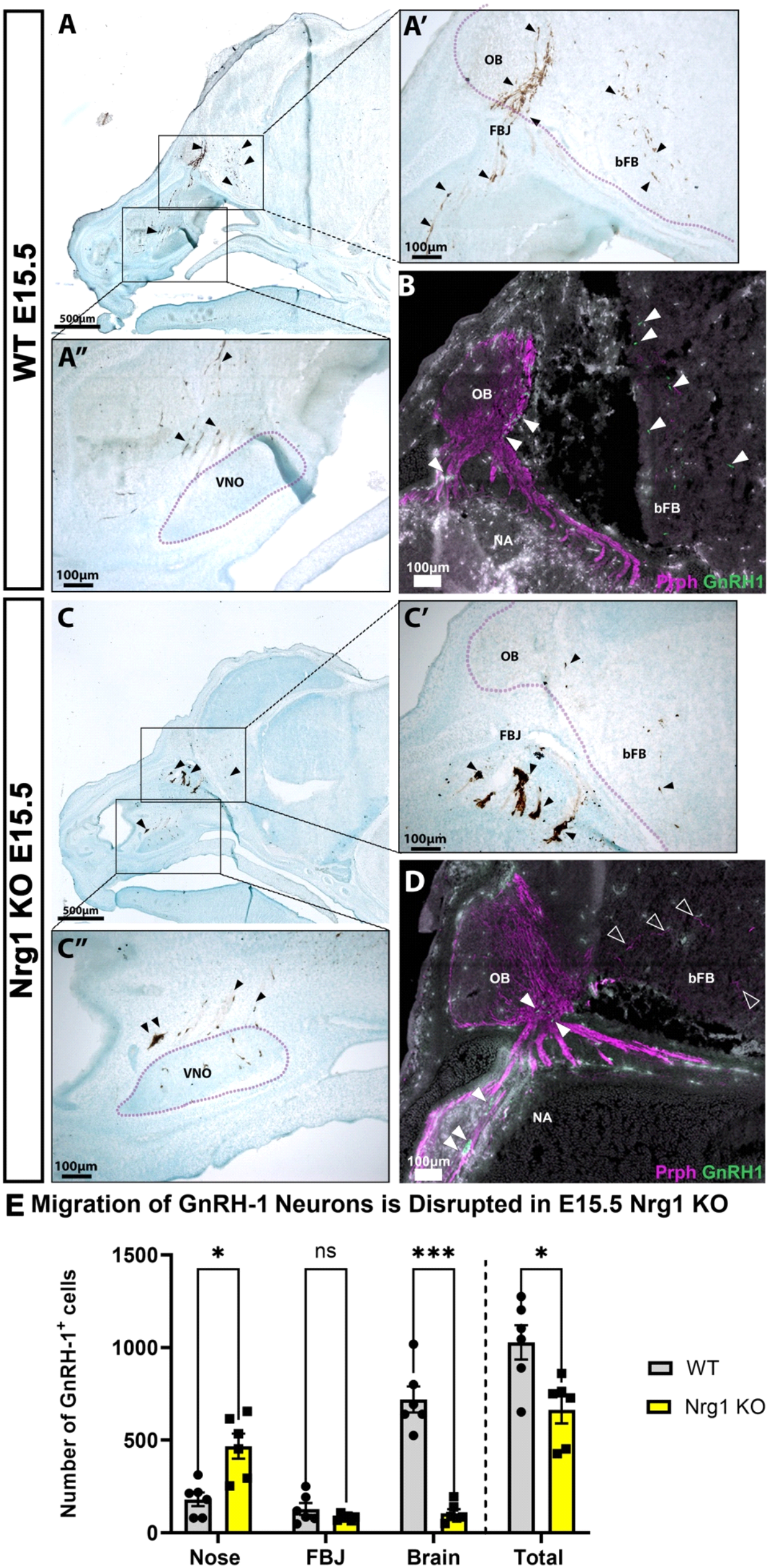
Nrg1 loss disrupts GnRH-1 neuronal migration into the forebrain. (A–A″, C–C″) GnRH-1 immunostaining in parasagittal sections of E15.5 WT (A–A″) and Nrg1 KO (C–C″) embryos. (A, C) Low-magnification views of the head; boxed regions are enlarged in A′ and C′ (forebrain junction, FBJ) and A″ and C″ (vomeronasal organ, VNO). (A′, C′) GnRH-1-positive neurons at the FBJ. Dotted lines delineate the boundary between the olfactory bulb (OB) and the basal forebrain (bFB). In WT embryos, GnRH-1-positive neurons cross the FBJ and are dispersed throughout the bFB. In KO embryos, they accumulate in clusters at the FBJ, and few are found in the bFB. (A″, C″) GnRH-1-positive neurons next to the VNO (dotted outline) in both genotypes, with clustered cells in the KO. Black arrowheads indicate GnRH-1-positive neurons. (B, D) Immunofluorescence for peripherin (Prph; magenta) and GnRH-1 (green) in WT (B) and KO (D) embryos. Filled white arrowheads indicate GnRH-1-positive neurons. In WT embryos, these neurons lie along Prph-positive fibers and within the bFB. In KO embryos, they are confined to Prph-positive fibers in the nasal area (NA) and near the forebrain entry site. Open arrowheads indicate Prph-positive fibers within the bFB. (E) Quantification of GnRH-1-positive neurons in the nose, FBJ and brain, and in all three regions combined (Total). Compared with WT, Nrg1 KO embryos have more GnRH-1-positive neurons in the nose and fewer in the brain and overall. Counts at the FBJ are not significantly different. Bars show mean ± SEM; dots are individual embryos (n = 6 per genotype). *P < 0.05; ***P < 0.001; ns, not significant (unpaired two-tailed t-test). Scale bars, 500 µm (A, C) and 100 µm (A′, A″, B, C′, C″, D).

Olfactory fibers in Nrg1 KO embryos appeared less organized than those in controls, but they still reached the OBs (Fig. 11B,D). Notably, peripherin-positive TN projections were also detected in the brain, suggesting that some olfactory and TN fibers could still reach their brain targets despite reduced OECs. In this model, OEC defects appear to impair the ability of GnRH-1 neurons to reach their targets more severely than they affect the projections of nasal neuron axons to the brain.

### Rare *ERBB2* missense variants are enriched in congenital hypogonadotropic hypogonadism

The disruption of GnRH-1 neuronal migration into the forebrain in Nrg1 KO mice prompted us to ask whether rare variants in the NRG1-ERBB signaling pathway are enriched in individuals with congenital hypogonadotropic hypogonadism (CHH). We therefore examined *NRG1* and three genes encoding ERBB receptors (*ERBB2*, *ERBB3*, and *ERBB4*) in the human CHH cohort and compared rare-variant burden between the CHH cohort and gnomAD population database.

Rare *ERBB2* missense alleles (minor allele frequency <0.1%) were more frequent in the CHH cohort than in gnomAD (4 of 2,790 alleles vs. 76 of 1,603,864 alleles, *P* = 1.2 × 10⁻⁵). The four alleles in the CHH cohort were accounted for by two probands with normosmic idiopathic hypogonadotropic hypogonadism (nIHH), each homozygous for a rare *ERBB2* missense variant. We also identified a female proband with KS who carried two heterozygous *ERBB2* variants of unresolved phase. We detected no enrichment of rare variants in *NRG1, ERBB3, or ERBB4.* Table 1 lists the rare variants identified in *ERBB2* and other known CHH-associated genes, along with their allele frequencies and *in silico* predictions. All 10 variants identified across the three families were classified as variants of uncertain significance under ACMG/AMP criteria. In Family 3, one *ERBB2* missense variant (p.Pro1121His) was apparently de novo in the proband. Both male probands (Families 1 and 2) showed signs of neonatal hypogonadism and had absent puberty. Additional clinical findings included congenital heart disease in the proband from Family 1 and type 1 diabetes, syndactyly, and clinodactyly in the proband from Family 3 (Fig. 12).

**Fig 12.**
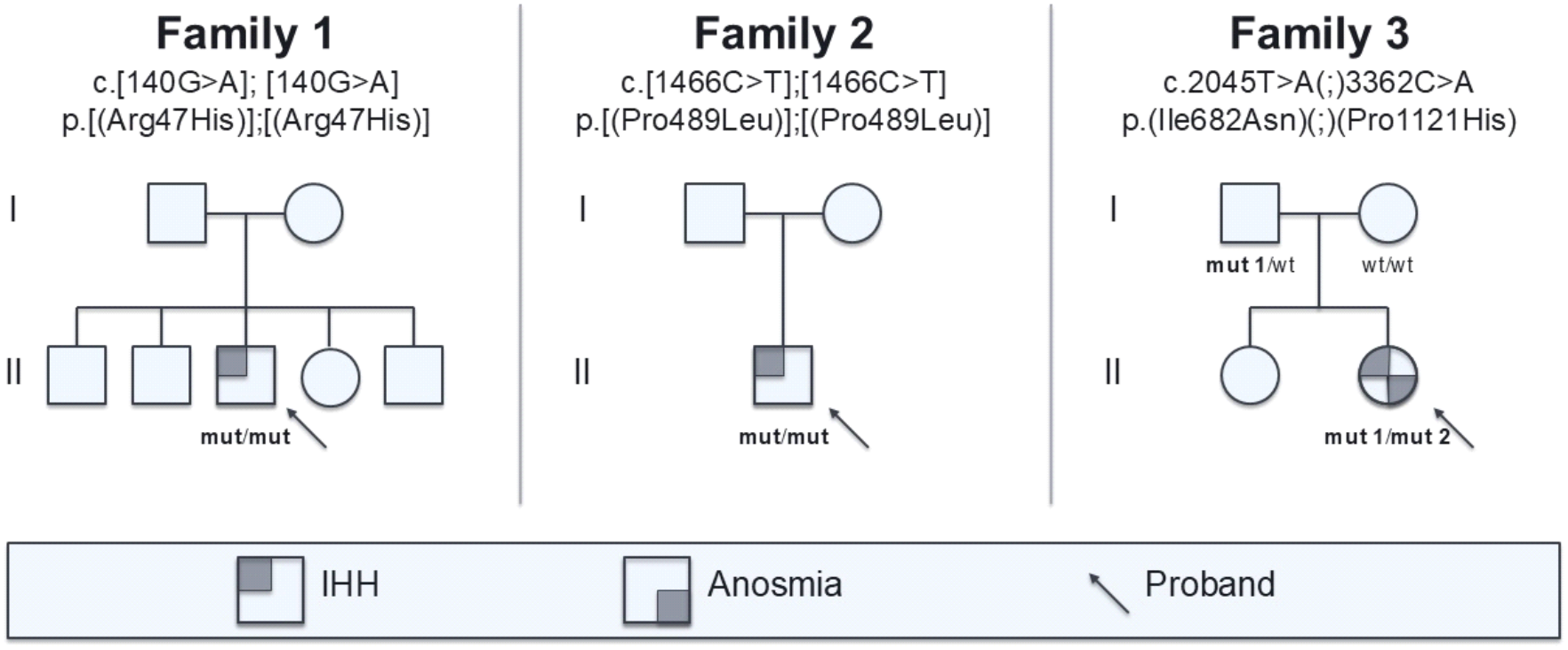
Pedigrees of three families with rare *ERBB2* missense variants and congenital hypogonadotropic hypogonadism. Rare *ERBB2* missense variants in three families with congenital hypogonadotropic hypogonadism. Pedigrees, *ERBB2* genotypes, and clinical features of the three probands. Arrows identify probands. Upper-left and lower-right shading indicate idiopathic hypogonadotropic hypogonadism (IHH) and anosmia, respectively. The male probands in Families 1 and 2 had normosmic IHH and were homozygous for p.Arg47His and p.Pro489Leu, respectively. The female proband in Family 3 had Kallmann syndrome and carried two heterozygous *ERBB2* variants, paternally inherited p.Ile682Asn and apparently de novo p.Pro1121His. The phase of these variants was unresolved. *ERBB2* variants are annotated relative to NM_004448.4.

**Table 1.** Summary of rare missense variants identified across Families 1-3, in silico pathogenicity predictions, and ACMG/AMP classifications. Allele counts for rare *ERBB2* missense variants observed in homozygous individuals with congenital hypogonadotropic hypogonadism (CHH) and in gnomAD exomes. The two homozygous CHH probands contributed four variant alleles (4 of 2,790 alleles in the CHH cohort versus 76 of 1,603,864 alleles in gnomAD exomes; reported *P* = 1.2 × 10⁻⁵). Each variant met a minor allele frequency threshold of <0.1%. In silico predictions and ACMG/AMP evidence codes for the variants shown in the same order. All 10 variants were classified as variants of uncertain significance (VUS).

| **Family** | **Gene** | **RefSeq Transcript** | **cDNA Change** | **Protein Change** | **Zygosity** | **Inheritance** | **gnomAD AF** | **CADD** | **REVEL** | **Eigen** | **SpliceAI** | **PolyPhen-2** | **SIFT** | **Mutation Taster** | **FATHMM** | **ACMG/AMP Classification (Criteria)** |
|---|---|---|---|---|---|---|---|---|---|---|---|---|---|---|---|---|
| 1 | *CHD7* | NM_017780.4 | c.2780C>G | p.Ala927Gly | Heterozygous | Unknown | 0 | 20.20 | 0.140 | 2.28 | 0.00 | 0.030 | 0.217 | Polymorphism | 0.333 | VUS (PM2_Supporting, PP2, BP4) |
| 1 | *ERBB2* | NM_004448.4 | c.140G>A | p.Arg47His | Homozygous | Unknown | 4.5626E-4 | 23.60 | 0.276 | 2.44 | 0.00 | 0.022 | 0.083 | Polymorphism | 0.332 | VUS (BP4) |
| 2 | *LHX3* | NM_178138.6 | c.448C>A | p.Gln150Lys | Heterozygous | Unknown | 0 | 24.20 | 0.432 | 2.54 | 0.00 | 0.223 | 0.477 | Disease causing | 0.902 | VUS (PM2_Supporting) |
| 2 | *ERBB2* | NM_004448.4 | c.1466C>T | p.Pro489Leu | Homozygous | Unknown | 7.363E-4 | 24.20 | 0.458 | 5.86 | 0.02 | 0.999 | 0.043 | Polymorphism | 0.553 | VUS (PP3) |
| 2 | *NOS1* | NM_000620.5 | c.1783G>A | p.Gly595Ser | Heterozygous | Unknown | 5.23984E-3 | 27.10 | 0.383 | 5.85 | 0.00 | 0.936 | 0.411 | Polymorphism | 0.947 | VUS (BS1_Supporting) |
| 3 | *PLXND1* | NM_015103.3 | c.3233G>A | p.Arg1078His | Heterozygous | Maternal | 5.4255E-4 | 25.80 | 0.383 | 4.03 | 0.00 | 0.880 | 0.059 | Polymorphism | 0.128 | VUS (—) |
| 3 | *DUSP6* | NM_001946.4 | c.382C>T | p.Arg128Trp | Heterozygous | Maternal | 9.372E-5 | 26.50 | 0.222 | 5.43 | 0.00 | 0.728 | 0.051 | Polymorphism | 0.915 | VUS (—) |
| 3 | *POLR3B* | NM_018082.6 | c.2155A>G | p.Met719Val | Heterozygous | Maternal | 4.11E-6 | 21.70 | 0.589 | 2.90 | 0.01 | 0.168 | 0.015 | Polymorphism | 0.892 | VUS (PM2_Supporting, PP3) |
| 3 | *ERBB2* | NM_004448.4 | c.2045T>A | p.Ile682Asn | Heterozygous | Paternal | 6.8E-7 | 22.30 | 0.228 | 1.96 | 0.00 | 0.004 | 0.236 | — | 0.391 | VUS (PM2_Supporting, BP4) |
| 3 | *ERBB2* | NM_004448.4 | c.3362C>A | p.Pro1121His | Heterozygous | *De novo* | 0 | 17.05 | 0.145 | 1.17 | 0.00 | 0.212 | 0.048 | — | 0.200 | VUS (PM6, PM2_Supporting, BP4)* |

Abbreviations: ACMG/AMP, American College of Medical Genetics and Genomics/Association for Molecular Pathology; AF, allele frequency; BP4, benign computational evidence; BS1, allele frequency greater than expected for disorder; CADD, Combined Annotation Dependent Depletion (Phred-scaled score); FATHMM, Functional Analysis through Hidden Markov Models; gnomAD, Genome Aggregation Database (exome dataset); MANE, Matched Annotation from NCBI and EMBL-EBI; PM2, absent or ultra-rare in population databases; PM6, assumed de novo without confirmation of paternity and maternity; PolyPhen-2, Polymorphism Phenotyping v2; PP2, missense variant in a gene with a low rate of benign missense variation; PP3, pathogenic computational evidence; REVEL, Rare Exome Variant Learner; SIFT, Sorting Intolerant From Tolerant; VUS, variant of uncertain significance.

## Discussion

Our findings identify neuron-glia signaling as a central mechanism controlling OEC development and link Gli3-dependent olfactory neurogenesis to the establishment of the glial environment required for olfactory connectivity and GnRH-1 neuronal migration.

Previous work showed that Gli3 loss reduces olfactory neurogenesis and nearly eliminates OECs (Taroc et al., 2020). Here, we compared Gli3-null, hypomorphic, and neural crest conditional mutants. We also analyzed single-cell transcriptomic data. Our findings suggest that OEC defects in Gli3 knockout mice do not arise solely from a direct requirement for Gli3 in neural crest-derived glia. Instead, OEC differentiation appears to depend on signals from developing nasal chemosensory neurons and their axons. Nrg1 may play a major role in this inductive environment. The persistence of other neural crest-derived glia in Gli3 KO embryos is informative. Although differentiated OECs are essentially absent, SCPs, immature Schwann cells, and Schwann cells remain detectable (Figs. 1 and 8), indicating that Gli3 loss specifically disrupts the program leading to OEC formation. This finding is consistent with the molecular divergence between OECs (Fabp7, Nell2) and Schwann cells (Cdh6, Mpz, Mbp) (Taroc et al., 2025), and suggests that the local neuronal environment contributes to OEC specification, expansion, maturation, or maintenance.

The Gli3^Pdn/Pdn^ hypomorph supports this relationship. In fact, these mutants show an approximately 55% reduction in olfactory neurons and a comparable reduction in OECs (Fig. 3), similar to what was previously reported for Ascl1 mutants (Taroc et al., 2020). In contrast, complete Gli3 loss produces an OEC deficit far more severe than the neuronal reduction. Thus, OEC abundance normally scales with the size of the neuronal population, but neuronal number alone cannot explain the Gli3-null phenotype. Complete Gli3 loss appears to alter both the quantity and the signaling properties of the neurons that support OEC development.

The neural crest conditional experiments point in the same direction. Wnt1Cre2-mediated Gli3 deletion significantly reduces OEC number and alters OEC distribution, but, unlike in Gli3^Xt/Xt^ embryos, Sox10+ OECs are still found along olfactory fibers. Wnt1Cre2-mediated Gli3 loss therefore does not prevent these cells from entering the OEC program but likely impacts the expansion of this cell lineage. The OEC reduction parallels a comparable reduction in nasal chemosensory neurons (Fig. 6). Together with the dependence of olfactory and vomeronasal organ development on properly developed NC-derived surrounding tissues (Forni et al., 2013; LaMantia et al., 2000), these experiments strongly suggest that a substantial component of the Gli3-null phenotype results from disruption of the environment generated by the developing nasal epithelium.

It is important, though, to mention that the Wnt1Cre conditional approach has important limitations. In fact, Wnt1Cre and Wnt1Cre2 recombine in subsets of cells contributing to the chemosensory epithelia and the developing brain, in addition to NC derivatives including a subset of olfactory and vomeronasal sensory neurons (Forni et al., 2011; Katoh et al., 2011; Murdoch et al., 2012; Taroc et al., 2025). The neuronal reduction in Wnt1Cre2;Gli3^flox/flox^ mutants may therefore reflect loss of Gli3 within the olfactory neurogenic lineage itself. In addition, the NC-derived nasal mesenchyme controls the development of the olfactory and vomeronasal epithelia (Forni et al., 2013; LaMantia et al., 2000), so Gli3 deletion in this tissue could indirectly impair neurogenesis. Finally, OECs and other glia can themselves influence the development and survival of olfactory neurons, so a primary glial defect could secondarily reduce neuronal number, and vice versa.

Because the glial, neuronal, and mesenchymal compartments are interdependent and Wnt1Cre targets all of them to some extent, this model cannot resolve the relationship between reduced OEC and neuron numbers in the cKOs. A more selective Sox10Cre strategy could have helped distinguish these possibilities (Taroc et al., 2025), but Sox10Cre transgene (Matsuoka et al., 2005) and Gli3 are linked on mouse chromosome 13, so generating the required genotype depends on meiotic recombination between the loci.

Consequently, the most direct conclusion is that Wnt1Cre2-mediated loss of Gli3 does not prevent the establishment of the OEC lineage, and more specific interpretations should be made with caution.

Our transcriptomic analyses of Gli3 KO indicate that this olfactory cellular environment is altered at multiple levels (Fig. 8). The few neurons forming in Gli3-null embryos appear to have an abnormal transcriptomic identity, with changes in specification and axonal genes (Phox2b, Phox2a, Hand2, Tlx2, Hmx2, Nefl, Nefm, Unc5c, Slit3, Sema6d, Cdh6, and L1cam) and a striking increase in Nrg3, detected in 54.5% of Gli3-null neurons compared with 2.8% of WT neurons, together with increased Slit2, Slit3, and Sema6d. Gli3-deficient axons are therefore likely to present developing glia with a qualitatively different combination of trophic, guidance, and cell-contact signals, rather than simply less of otherwise normal input.

The glial transcriptome reflects this altered axonal environment. Gli3 KO glia show changes in receptors that interpret neuronal signals (Epha3, Epha4, Epha5, Nrp1, Nrp2, Plxna4, Ntrk3, and Gfra3), in adhesion molecules (Cdh2, Cdh6, Alcam, and Jag1), and in integrin and extracellular-matrix components, while Gli3^Pdn/Pdn^ glia show changes in Ncam1 (neural cell adhesion molecule 1), L1cam, Notch1 (notch receptor 1), Fgfr1 (fibroblast growth factor receptor 1), Ntrk3, Tead1 (TEA domain transcription factor 1), Plp1, Pmp22, and Mpz, most prominently in Schwann cells and OECs. Because OEC differentiation occurs in close association with growing olfactory and vomeronasal axons, these changes may reflect disruption of the axon-glia signaling interface.

Within this network, NRG signaling emerges as a particularly important neuron-derived component. In peripheral nerves, axonal NRG1 signals through ERBB2/ERBB3 on SCPs and Schwann cells to regulate their survival, proliferation, differentiation, and axonal interactions (Birchmeier and Nave, 2008; Garratt et al., 2000; Meyer and Birchmeier, 1995). NRG-1 is expressed by nasal chemosensory neurons in the developing nose. A recent publication on human embryos showed that NRG1 signaling is a major pathway controlling craniofacial development dependent on neural crest-derived mesenchyme (Erickson et al., 2026). In line with this, our CellChat analysis also identified NRG1 as a prominent predicted signal from nasal neurons to SCPs and their glial derivatives, which express ErbB3, with more limited detection of ErbB2 transcripts (Fig. 9).

The altered balance of neuregulin signaling in Gli3 KOs may be particularly important. Neuronal Nrg3 levels increase markedly, while the overall loss of neurons reduces the neuronal source of Nrg1. Together, these findings suggest that the remaining Gli3-null neurons have a different neuregulin profile (Figs. 8 and 9). NRG1 can activate ERBB3-containing receptor complexes, whereas NRG3 preferentially signals through ERBB4-containing complexes. The altered balance of neuronal NRG1 and NRG3 expression could therefore modify the activation of distinct ERBB receptor complexes in developing glia. This possibility is speculative and requires direct testing.

To determine whether Nrg1 signaling contributes to OEC loss, we analyzed KO mice. The Nrg1-null phenotype provides strong functional evidence that NRG1 signaling is required for a normal OEC population: Nrg1 loss reduces Sox10-positive glial cell density at the OB surface and FBJ by approximately 80% (Fig. 10N,O). The remaining Sox10-positive cells can express Nell2, indicating that NRG1 is not essential for establishing OEC identity but may be especially important for SCP recruitment, expansion, survival, or maintenance. This role parallels NRG1’s function in peripheral Schwann cell development and extends the NRG1-ERBB2/3 axon-glia signaling paradigm to the olfactory system.

Together, these findings support a model in which Gli3-dependent differentiation shapes both the number of nasal chemosensory neurons and the molecular identity of their axonal signaling environment. Developing neurons provide NRG1 and other axonal signals to ERBB2/ERBB3-expressing neural crest-derived precursors, promoting OEC formation and maintenance. In turn, OECs provide the organized axonal environment required for olfactory and TN connectivity and, likely, GnRH-1 motility (Geller et al., 2013; Miller et al., 2018; Pingault et al., 2013). Gli3 disruption perturbs both sides of this reciprocal interaction.

The consequences of disrupting this neuron-glia interaction extend beyond OEC development. In Gli3 KO embryos, Prokr2 lineage tracing shows that TN neurons are generated in normal numbers, as previously observed for GnRH-1 neurons, but TN and GnRH-1 neurons accumulate in the nasal region while projections toward the brain are profoundly disorganized (Fig. 2). Thus, the major defect is not neurogenesis but organization and connectivity.

In Gli3^Pdn/Pdn^ embryos, by contrast, a substantial OEC population remains (Fig. 3G-I; Fig. 5B′,D-F), TN fibers can partially circumvent the fibrocellular mass, and GnRH-1 migration is delayed, but by E17.5 the number of GnRH-1 neurons in the brain no longer differs significantly between genotypes (Fig. 4C,D,H-J″). These observations support a threshold model in which a partial OEC scaffold sustains delayed or alternative TN trajectories, whereas severe OEC depletion destabilizes the migratory pathway.

Nrg1 loss causes both severe OEC depletion and disorganization of the olfactory projections, with accumulation of GnRH-1 neurons in the nasal compartment and markedly reduced migration into the brain (Figs. 10 and 11). Thus, disruption of NRG1 signaling is sufficient to reproduce major features of the Gli3-null phenotype. Total GnRH-1 neuronal numbers were also reduced in Nrg1 KO embryos (Fig. 11E). Notably, in these mutants we observed that while most of the GnRH-1 neurons failed to migrate to the brain, the fibers of the terminal nerve could be found invading the brain. This suggests some decoupling between the ability of the TN to invade the brain and the ability of GnRH-1 neurons to invade the brain in the presence of defective OECs.

Mutations affecting OEC development, including SOX10, can cause KS phenotypes (Pingault et al., 2013; Rojas et al., 2023). Our findings functionally link olfactory epithelial development to OEC differentiation in rodents and suggest that OEC development may be a key factor in KS etiology, where defective GnRH-1 migration is associated with a reduced or absent sense of smell.

Our human findings support a potential contribution of ERBB2 variation to CHH (Fig. 12 and Table 1). Within the NRG1 pathway genes examined, we identified three CHH families with rare ERBB2 variants: two males with normosmic IHH and one female with Kallmann syndrome (KS). None of these patients harbored any causal CHH genetic variants in known genes that could explain their phenotype. Our association of *ERBB2* variants in CHH adds to a growing literature of human disorders linked to *ERBB2* defects. To date, germline *ERBB2* variants have been associated with four distinct phenotypic presentations: (i) Familial clustering of solid tumors and myeloproliferative neoplasms, including polycythemia vera and essential thrombocytosis (Bao et al., 2021; Braunstein et al., 2021) linked to putative gain-of-function heterozygous missense variants; (ii) Heterozygous loss-of-function *ERBB2* missense variants linked to autosomal dominant GRACE syndrome (Growth Retardation and Craniofacial Malformations Caused by HER2 Deficiency) (Zhao et al., 2026). Key phenotypes in these patients include postnatal growth deficits, orofacial clefts (cleft lip/palate), short jaws, ocular dysgenesis, and skeletal and auditory anomalies. Notably, these human phenotypes support a role for NRG1-ERBB2 signaling in modulating craniofacial development (Erickson et al., 2026). (iii) Homozygous *ERBB2* missense mutations in one family with short-segment Hirschsprung disease along with club feet, axonal peripheral neuropathy, ptosis, and sensorineural hearing loss (Le et al., 2021) (iv) Left ventricular outflow tract obstruction defects linked to a single heterozygous missense variant in three individuals (Ampuja et al., 2025). Quite notably, in the family reported previously with homozygous *ERBB2* variants with Hirschsprung disease, an affected 9-year-old boy also presented with micropenis and was noted to have low testosterone. This latter finding dovetails with our finding of neonatal hypogonadism in both CHH males. Furthermore, the association of *ERBB2* variants with HSCR is consistent with the evolving data suggesting that certain forms of CHH represent neurocristopathies. The occurrence of congenital heart disease in Family 1 and skeletal abnormalities in Family 3 is also in keeping with the role of ERBB2 signaling in cardiac and skeletal development. Taken together, our human data suggest a contributory role for *ERBB2* variants to CHH pathogenesis that requires additional validation in independent cohorts along with functional validation of the variants. Altogether, our findings suggest that defects in neuron-glia signaling may be a key developmental mechanism contributing to the olfactory and reproductive phenotypes of CHH.

KS and CHH are genetically heterogeneous disorders with a well-established oligogenic component (Cangiano et al., 2021; Indirli et al., 2019; Pitteloud et al., 2010; Sykiotis et al., 2010). Although we cannot establish direct causality for the identified variants, they may contribute to disease etiology in combination with other genetic factors.

Notably, KS has been associated with Waardenburg syndrome and loss-of-function mutations in *SOX10*, implicating defective OEC development in impaired GnRH-1 neuronal migration (Pingault et al., 2013). Given the embryonic lethality associated with *Nrg1* or *Erbb2* inactivation in mice (Lee et al., 1995; Meyer and Birchmeier, 1995), severe biallelic loss-of-function mutations in these genes are unlikely to be compatible with postnatal survival in humans. Hypomorphic variants, however, may preserve sufficient signaling for embryonic survival while selectively compromising developmental processes underlying olfactory and reproductive function, thereby contributing to the genetic complexity of CHH.

## Methods

### Animals

Gli3^Pdn/Pdn^ (Hayasaka et al., 1980) and Gli3^Xt/Xt^ (Schimmang et al., 1992) were maintained on a C57BL/6J background and purchased from JAX (Jackson Laboratories). Prokr2^iCre^/ Ai14 (R26tdtomato) mice were previously described (Mohsen et al., 2017) and characterized (Amato et al., 2024). Gli3^Xt/Xt^ genotypes were obtained via PCR analysis with the following primers: Gli3-C3F: GGC CCA AAC ATC TAC CAA CAC ATA G, Gli3-C3R: GTT GGC TGC TGC ATG AAG ACT GAC, Gli3-XtJ580F: TAC CCC AGC AGG AGA CTC AGA TTA G, Gli3-XtJ580R: AAA CCC GTG GCT CAG GAC AAG. Gli3^Pdn/Pdn^ mice were genotyped using the following primers: Gli3 Pdn F5 (FWD on Exon 5): GTT CAA GTT GGT GCA TAG CTA CCA GGT TCC, Gli3 Pdn R6 (REV on Exon 6): TGT TTC CCA TTG TCC AAC CCT ACC C, Gli3 Pdn etn11F (FWD on Transposon): TTG AGC CTT GAT CAG AGT AAC TGT C. Primers used for genotyping Prokr2^iCre^ mice: Wild Type Forward: TCCCCACGGTAGTTGTGAAG, Wild Type Reverse: ATTGGTTGGTGTGGTTTGCAG, Mutant: CAGCAGGTTGGAGACTTTCCT Wnt1Cre2 (B6.Cg-*E2f1 ^Tg^ ^(Wnt1-cre)2Sor^* /J) mice (Lewis et al., 2013) were genotyped using generic Cre primers: Cre FWD: AGG TGT AGA GAA GGC ACT TAG C; Cre RVS: CTA ATC GCC ATC TTC CAG CAG G. Ai14 mice were genotyped following the B6.Cg-*Gt(ROSA)26Sor^tm14(CAG-tdTomato)Hze^*/J protocol available on jax.org. Nrg1 KO mice (B6.129(Cg)-*Nrg1^tm1.1Lwr^*/J) were purchased from JAX (JAX stock 037094) and genotyped using the recommended primers: 59893 (forward): CGA CTT TCT TCT TCC CAT TCT, 59894 (reverse): CCT TAC GGT CTA GAG GGA AAA C.

Euthanasia was performed via CO_2_, then immediate cervical dislocation. Mice of either sex were used for experiments. All animal experiments and procedures were completed in accordance with the guidelines of the Animal Care and Use Committee at the University at Albany, SUNY.

### Tissue Preparation

All embryos were collected from time-mated females, with the day of vaginal plug detection designated embryonic day 0.5 (E0.5). Collected embryos were subjected to 3.7% formaldehyde/PBS at 4°C for 2 h for fixation. Embryos were then transferred and submerged in 30% sucrose overnight, then embedded and frozen in O.C.T. (Tissue-Tek) before storing at −80°C. The CM3050S Leica cryostat was used to cryosection embedded embryos; tissue sections were collected using Superfrost Plus slides (VWR) at 18 µm thickness for immunofluorescent staining.

### Immunohistochemistry

The following primary antibodies and dilutions were used for this study: mouse-α-Sox10 (1:1000, Sigma), chicken- α-Peripherin (1:1500, Abcam), rabbit-α-Cdh6 (1:200, Invitrogen), sheep-α-Nell2 (1:250, R&D Systems), SW rabbit-α-GnRH-1 (1:6000, Susan Wray, NIH), goat-α-RFP (1:1000, Rockland), rabbit-α-Meis2 (1:1000, Abcam), goat-α-AP-2ε (1:500, R&D Systems), goat-α-OMP (1:4000, WAKO), goat-α-Gli3 (1:200, R&D Systems). Antigen retrieval was used for experiments utilizing mouse-α-Sox10, rabbit-α-RFP, rabbit-α-Meis2, goat-α-AP-2ε; slides were submerged in a citric acid solution, gradually heated to 95°C and maintained at this temperature for 15 min. Slides were then cooled for 15 min before proceeding with the standard immunohistochemical protocol.

### Immunofluorescence

For immunofluorescent staining, secondary antibodies selected for the correct species were conjugated with Alexa Fluor-488, Alexa Fluor-594, or Alexa Fluor-680 (Invitrogen and Jackson Laboratories). 4′,6′-diamidino-2-phenylindole (1:3000; Sigma-Aldrich) was used to counterstain sections and coverslips were mounted using Fluorogel (Electron Microscopy Sciences).

Confocal microscopy images were acquired on an LSM 710 microscope (Zeiss). Epifluorescence images were acquired on a DM4000 B LED fluorescence microscope equipped with a Leica DFC310 FX camera. Image analysis and quantifications were done using FIJI/ImageJ software. Each staining presented was replicated on three different animals.

### Chromogen-based Reactions

Chromogen-based reactions were performed as described previously (Forni et al., 2011a). The tissue was processed using a standard avidin-biotin-horseradish peroxidase/3,3′-diaminobenzidine (DAB) procedure. Nickel (II) sulfate heptahydrate (Sigma) was used to intensify the DAB reaction (black), followed by a counterstain with methyl green to visualize each stain. A Leica DM4000 B LED fluorescence microscope equipped with a Leica DFC310 FX 422 camera was used for brightfield acquisition. FIJI/ImageJ software was used for further evaluation. All staining experiments presented were replicated on three different animals.

### Single-cell RNA sequencing

Embryos were collected at E14.5, and careful excisions were performed to isolate the noses from 2 wild-type embryos, 2 Gli3^Pdn/Pdn^ embryos and 2 Gli3^Xt/Xt^ embryos. A dissecting microscope was used for dissections and embryos were kept in cold, sterile PBS during the procedure.

Further dissociation into single cells was performed using dissociation solution (Neural Isolation Enzyme with papain resuspended in Neural Basal Media, with 0.5 mg/mL collagenase A, 1.5 mM L-cysteine, and 100 U/mL DNase I). Preservation of single cells used cell freezing media (10% FBS and 90% DMSO) at −80°C. Tails were collected from embryos to be used for sex determination via PCR (Jarid1 F: CTGAAGCTTTTGGCTTTGAG; Jarid1 REV: CCACTGCCAAATTCTTTGG) and for genotyping.

Only male embryos of the desired genotype were used. To proceed with sequencing, the single-cell stocks were defrosted in a 37°C water bath, spun down, washed, and resuspended using warm 10% FBS in the neural basal medium. Quantification of cells was performed using a T20 automated cell counter (BioRad) and diluted to attain a cell concentration of ∼700-1200 cells/mL. Only samples with a viability of at least 90% were used for sequencing. All samples were processed in-house.

Single-cell sequencing was performed following the 10× Chromium Next GEM Single Cell 3′ Reagent Kit v3.1 protocol using the 10× Genomics Chromium Controller within the RNA Institute. Libraries generated using the 10× protocol were then submitted to be sequenced at the Center of Functional Genomics (UAlbany) using the Illumina NextSeq 2000 system. Quality control was performed on libraries before proceeding with sequencing by analyzing fragment size; only libraries with a fragment size between 200 and 500 bp were used in sequencing. For all datasets, sequencing depth was above 20,000,000 reads. Data analysis was done using FASTQ files first run through the 10×CELL RANGER pipeline to align each cell’s genome to a cell specific barcode into specific output files that can be fed into the R Package “Seurat” (Satija et al., 2015). The output files were filtered through CELL RANGER, which removes barcodes that are interpreted as background noise. “Seurat” was then used to do QC analysis to remove cells expressing more than 7500 genes, limiting the number of doublets. To reduce the number of dying cells a filter was set to eliminate cells with mitochondrial read rate >10% and expressed <500 genes. Cell cycle regression was used to limit cell clustering based on cell cycle stage. The function SCTransform was used in the normalization process to remove variability within the datasets. UMAP plots were used to visualize clustering. Clusters were identified based on known markers for the different cell populations in the nasal area visualized using Feature plots, violin plots and dot plots. Each cluster of interest went through the QC filters stated previously before generating lists of enriched genes and further subsetting. Predictive ligand-receptor analysis was performed using the CellChat R package (Jin et al., 2025) using “truncatedMean” with a trim of 0.2 to calculate communication probability, and allowing a minimum of three cells to be considered for analysis. Merged CellChat analysis was performed pairwise between genotypes.

### Human studies in patients with Congenital Hypogonadotropic Hypogonadism (CHH)

CHH cases were enrolled at the Reproductive Endocrine Unit (REU)/ Massachusetts General Hospital (MGH) of the Mass General Brigham research program. All human research protocols were approved by the institutional review board at the Massachusetts General Hospital. Participants provided written informed consent. CHH was defined by: (i) absent/incomplete puberty by 18 years of age; (ii) serum testosterone < 100 ng/dL (men) or estradiol < 20 pg/mL (women) with low/normal serum gonadotropins; (iii) normal anterior pituitary function; (iv) normal serum ferritin concentrations; and (v) normal magnetic resonance imaging of the pituitary region (Balasubramanian and Crowley, 2011). Both self-reported olfaction as well as University of Pennsylvania Smell Identification Test (UPSIT) scores were used to classify CHH with anosmia [i.e., (KS)] and normosmic CHH (nCHH) (Lewkowitz-Shpuntoff et al., 2012). Genetic Analysis: Exome sequencing data were available on 1,395 cases (915 males and 480 females) through long-standing research efforts. Rare sequence variants (RSVs) (minor allele frequency: <0.1%) were sought for in 4 candidate genes: *NRG1, ERBB2, ERBB3,* and *ERBB4*. Homozygous variants (protein-truncating and missense) and heterozygous protein-truncating variants, including nonsense and frameshift variants, were prioritized for case-control rare variant burden testing. The total number of alternate and reference alleles across each gene was aggregated into an alternate allele count (AAC) and reference allele count (RAC). The AACs and RACs were used in a rare variant burden test comparing the CHH cases against variants in each candidate gene reported in the gnomAD database (Guez et al., 2026). Genetic data from available family members were used to evaluate for variant segregation whenever possible. All variants are reported using standard HGVS nomenclature. Clinical Phenotyping: Clinical phenotypes were characterized through retrospective review of available medical records within the MGH REU research database for subjects with *ERBB2* variants, including demographic information, clinical presentation, endocrine history, laboratory findings, olfactory function, neuroimaging, physical examination findings, growth parameters, developmental history, congenital anomalies, family history.

Olfactory function was assessed using the University of Pennsylvania Smell Identification Test (UPSIT) (Doty et al., 1984) when available. We reviewed brain magnetic resonance imaging (MRI) findings and endocrine laboratory evaluations as part of clinical phenotyping.

## Acknowledgements

This work was supported by the Eunice Kennedy Shriver National Institute of Child Health and Human Development (NICHD) under grants R01HD097331 (P.E.F.), R01HD114827 (P.E.F.), P50HD104224 (S.B.S; R.B) and K23HD117006 (M.S) and National Institute of Dental and Craniofacial Research (NIDCR) under grant R01DE031452 (R.B). Open Access funding provided by the National Institutes of Health. Deposited in PMC for immediate release.

The Zeiss 980 microscope at the University at Albany was funded by the Office of the Director, NIH, under Award Number S10OD028600.

## Data Availability

Single-cell RNA sequencing datasets generated in this study are available through the Gene Expression Omnibus (GEO) database, under GEO accession number: GSE361779 (https://www.ncbi.nlm.nih.gov/geo/query/acc.cgi?acc=GSE361779)

---

**Figure S1.**
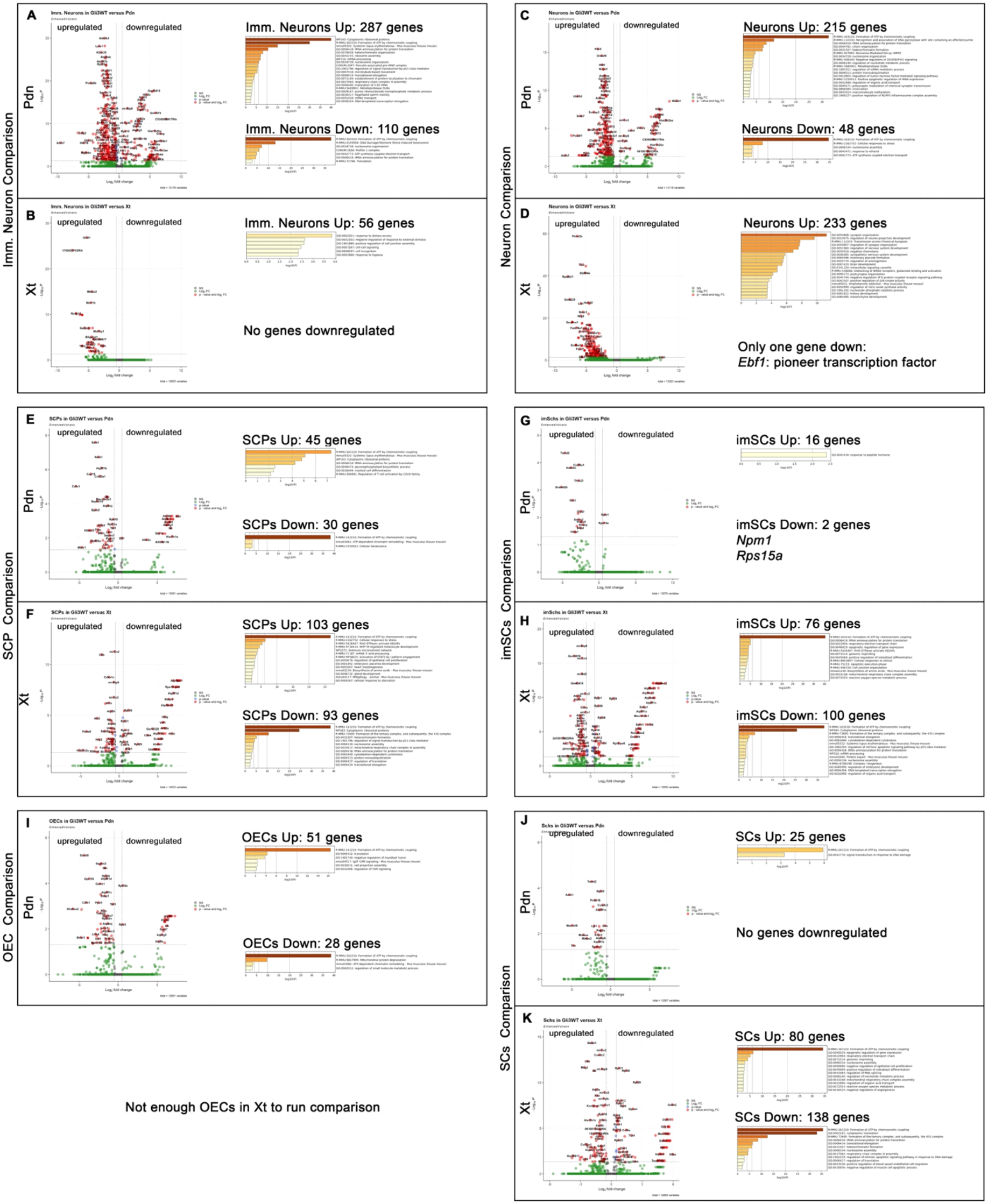
Cell type-specific differential gene expression and functional enrichment in Gli3 mutants. Volcano plots and corresponding functional enrichment analyses comparing neuronal and glial populations from Gli3^Pdn/Pdn^ or Gli3^Xt/Xt^ mutants with WT controls. **(A, B)** Immature neurons exhibited 287 upregulated and 110 downregulated genes in Gli3^Pdn/Pdn^ samples (A), compared with 56 upregulated genes and no downregulated genes in Gli3^Xt/Xt^ samples (B). **(C, D)** Neurons exhibited 215 upregulated and 48 downregulated genes in Gli3^Pdn/Pdn^ samples (C), compared with 233 upregulated genes and one downregulated gene, *Ebf1*, in Gli3^Xt/Xt^ samples (D). **(E, F)** Schwann cell precursors (SCPs) exhibited 45 upregulated and 30 downregulated genes in Gli3^Pdn/Pdn^ samples (E), compared with 103 upregulated and 93 downregulated genes in Gli3^Xt/Xt^ samples (F). **(G, H)** Immature Schwann cells (imSCs) exhibited 16 upregulated genes and two downregulated genes, *Npm1* and *Rps15a*, in Gli3^Pdn/Pdn^ samples (G), compared with 76 upregulated and 100 downregulated genes in Gli3^Xt/Xt^ samples (H). **(I)** Olfactory ensheathing cells (OECs) from Gli3^Pdn/Pdn^ samples exhibited 51 upregulated and 28 downregulated genes. Insufficient OECs were recovered from Gli3^Xt/Xt^ samples to perform an equivalent comparison. **(J, K)** Schwann cells (SCs) exhibited 25 upregulated genes and no downregulated genes in Gli3^Pdn/Pdn^ samples (J), compared with 80 upregulated and 138 downregulated genes in Gli3^Xt/Xt^ samples (K). Volcano plots display log₂ fold change against −log₁₀(*P* value); upregulated and downregulated genes are positioned as indicated in each plot. Red points meet both the significance and fold-change thresholds, green points meet only the fold-change threshold, blue points meet only the significance threshold, and gray points meet neither threshold. Selected genes are labeled. Functional enrichment bar plots show enriched terms for the indicated upregulated or downregulated gene sets, ranked by −log₁₀(*P*)

**Figure S2.**
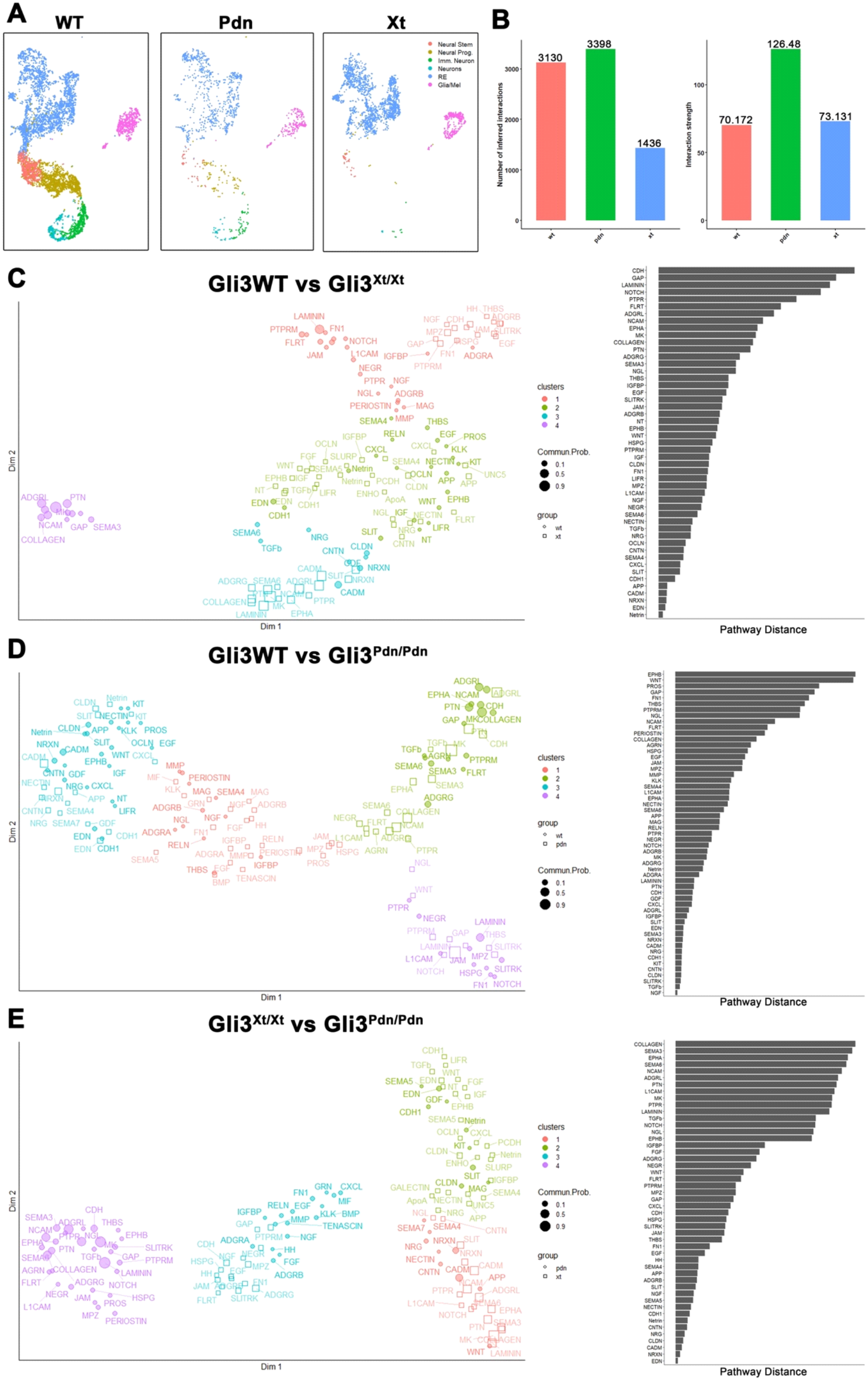
Gli3 mutations alter cell population representation and inferred intercellular communication. (A) UMAP plots of WT, Pdn and Xt datasets, colored by annotated cell population: neural stem cells, neural progenitors, immature neurons, neurons, respiratory epithelium (RE) and glial/melanocytic cells (Glia/Mel). (B) Total number of inferred ligand–receptor interactions (left) and aggregate interaction strength (right) for each genotype. Interaction numbers were 3,130, 3,398 and 1,436, and aggregate interaction strengths were 70.172, 126.480 and 73.131, for WT, Pdn and Xt, respectively. (C–E) Pairwise comparisons of inferred communication networks between WT and Xt (C), WT and Pdn (D), and Xt and Pdn (E). Scatter plots (left) show the joint embedding and clustering of signaling pathways according to communication-network similarity. Colors indicate pathway clusters, symbols distinguish the compared genotypes (circles and squares), and symbol size represents communication probability. Horizontal bar plots (right) rank pathways by their distance between the compared datasets; larger distances indicate greater differences in inferred network organization.

**Figure S3.**
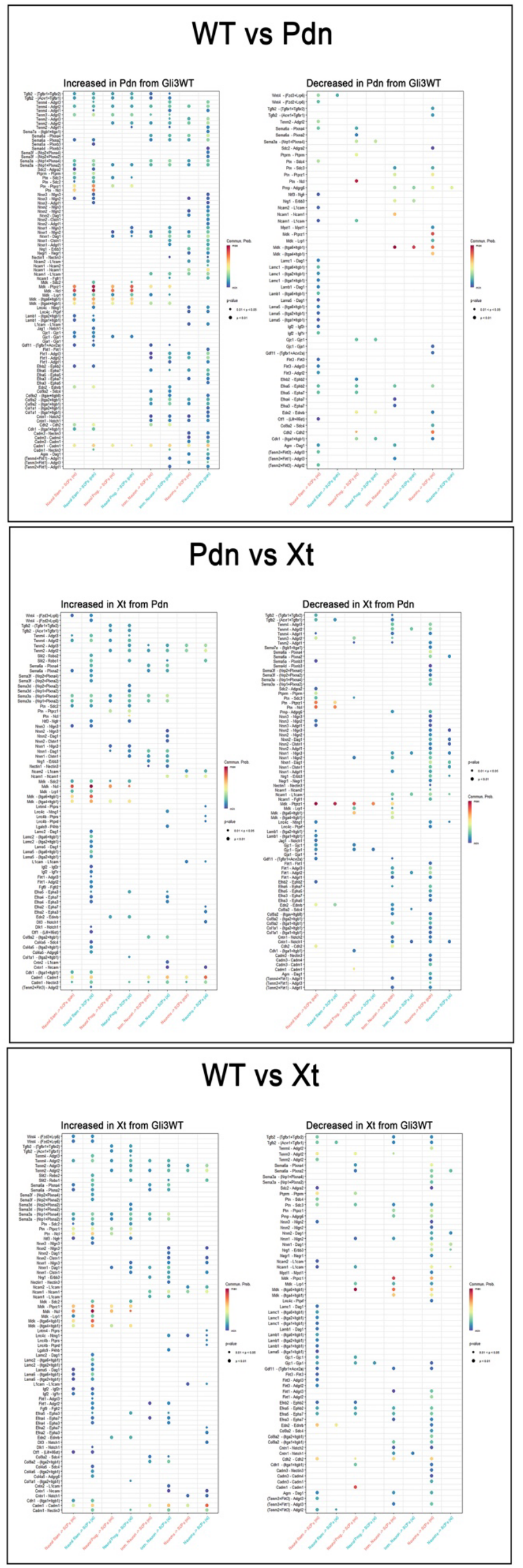
Changes in Ligand-Receptor interactions between control and Gli3 mutants. Dot plots generated from CellChat merged objects showing the significantly changing ligand and receptor interactions from the Neural Stem, Neural Progenitor, Immature Neuron, and Neuron clusters as “Senders” and the SCPs as “Receiver”. The comparisons were performed on WT vs Gli3^Pdn/Pdn^, Gli3^Pdn/Pdn^ vs Gli3^XT/XT^, and WT vs Gli3^XT/XT^.

## REFERENCES

Ahn, S., Joyner, A.L., 2004. Dynamic changes in the response of cells to positive hedgehog signaling during mouse limb patterning. Cell 118, 505–516.

Amato, E., Jr., Taroc, E.Z.M., Forni, P.E., 2024. Illuminating the terminal nerve: Uncovering the link between GnRH-1 neuron and olfactory development. J Comp Neurol 532, e25599.

Ampuja, M., Ericsson, S., Paatero, I., Chowdhury, I., Villman, J., Broberg, M., Ramste, A., Balboa, D., Ojala, T., Chong, J.X., Bamshad, M.J., Priest, J.R., Varjosalo, M., Kivela, R., Helle, E., 2025. The ERBB2 c.1795C>T, p.Arg599Cys variant is associated with left ventricular outflow tract obstruction defects in humans. HGG Adv 6, 100446.

Asher, J.H., Jr., Harrison, R.W., Morell, R., Carey, M.L., Friedman, T.B., 1996. Effects of Pax3 modifier genes on craniofacial morphology, pigmentation, and viability: a murine model of Waardenburg syndrome variation. Genomics 34, 285–298.

Balasubramanian, R., Crowley, W.F., Jr., 2011. Isolated GnRH deficiency: a disease model serving as a unique prism into the systems biology of the GnRH neuronal network. Mol Cell Endocrinol 346, 4–12.

Balasubramanian, R., Plummer, L., Sidis, Y., Pitteloud, N., Martin, C., Zhou, Q.Y., Crowley, W.F., Jr., 2011. The puzzles of the prokineticin 2 pathway in human reproduction. Mol Cell Endocrinol 346, 44–50.

Bao, R., Ng, A., Sasaki, M., Esai Selvan, M., Katti, A., Lee, H., Huang, L., Skol, A.D., Lavarino, C., Salvador, H., Klein, R.J., Gumus, Z.H., Mora, J., Onel, K., 2021. Functional Common and Rare ERBB2 Germline Variants Cooperate in Familial and Sporadic Cancer Susceptibility. Cancer Prev Res (Phila) 14, 441–454.

Barraud, P., Seferiadis, A.A., Tyson, L.D., Zwart, M.F., Szabo-Rogers, H.L., Ruhrberg, C., Liu, K.J., Baker, C.V., 2010. Neural crest origin of olfactory ensheathing glia. Proc Natl Acad Sci U S A 107, 21040–21045.

Barraud, P., St John, J.A., Stolt, C.C., Wegner, M., Baker, C.V., 2013. Olfactory ensheathing glia are required for embryonic olfactory axon targeting and the migration of gonadotropin-releasing hormone neurons. Biol Open 2, 750–759.

Baxter, L.L., Hou, L., Loftus, S.K., Pavan, W.J., 2004. Spotlight on spotted mice: a review of white spotting mouse mutants and associated human pigmentation disorders. Pigment Cell Res 17, 215–224.

Birchmeier, C., Nave, K.A., 2008. Neuregulin-1, a key axonal signal that drives Schwann cell growth and differentiation. Glia 56, 1491–1497.

Braunstein, E.M., Chen, H., Juarez, F., Yang, F., Tao, L., Makhlin, I., Williams, D.M., Chaturvedi, S., Pallavajjala, A., Karantanos, T., Martin, R., Wohler, E., Sobreira, N., Gocke, C.D., Moliterno, A.R., 2021. Germline ERBB2/HER2 Coding Variants Are Associated with Increased Risk of Myeloproliferative Neoplasms. Cancers (Basel) 13.

Britsch, S., Goerich, D.E., Riethmacher, D., Peirano, R.I., Rossner, M., Nave, K.A., Birchmeier, C., Wegner, M., 2001. The transcription factor Sox10 is a key regulator of peripheral glial development. Genes Dev 15, 66–78.

Cangiano, B., Swee, D.S., Quinton, R., Bonomi, M., 2021. Genetics of congenital hypogonadotropic hypogonadism: peculiarities and phenotype of an oligogenic disease. Hum Genet 140, 77–111.

Doty, R.L., Shaman, P., Kimmelman, C.P., Dann, M.S., 1984. University of Pennsylvania Smell Identification Test: a rapid quantitative olfactory function test for the clinic. Laryngoscope 94, 176–178.

Erickson, A.G., Gershtein, Y., Galimullina, R., Waern, F., Riba, T., Kaiser, M., Schnyder, D., Li, L., Vaulin, N., Samuelsson, S., Murtazina, A., Isaev, S., Bouderlique, T., Parobkova, V., Zeberg, H., Zikmund, T., Kaiser, J., Fried, K., Shagimardanova, E.I., Shigapova, L., Gazizova, G.R., Reva, I.V., Deviatiiarov, R., Vymazalova, K., Goovaerts, S., Lor, Y.K., Castelo-Branco, G., Claes, P., Li, X., Gusev, O., Chagin, A.S., Sundstrom, E., Kharchenko, P.V., Adameyko, I., 2026. Atlas of cell types and regulatory elements underlying human facial diversity. Nat Genet 58, 2645–2659.

Feng, W., Simoes-de-Souza, F., Finger, T.E., Restrepo, D., Williams, T., 2009. Disorganized olfactory bulb lamination in mice deficient for transcription factor AP-2epsilon. Mol Cell Neurosci 42, 161–171.

Forni, P.E., Bharti, K., Flannery, E.M., Shimogori, T., Wray, S., 2013. The indirect role of fibroblast growth factor-8 in defining neurogenic niches of the olfactory/GnRH systems. J Neurosci 33, 19620–19634.

Forni, P.E., Taylor-Burds, C., Melvin, V.S., Williams, T., Wray, S., 2011. Neural crest and ectodermal cells intermix in the nasal placode to give rise to GnRH-1 neurons, sensory neurons, and olfactory ensheathing cells. J Neurosci 31, 6915–6927.

Fotaki, V., Price, D.J., Mason, J.O., 2011. Wnt/beta-catenin signaling is disrupted in the extra-toes (Gli3(Xt/Xt)) mutant from early stages of forebrain development, concomitant with anterior neural plate patterning defects. J Comp Neurol 519, 1640–1657.

Garratt, A.N., Voiculescu, O., Topilko, P., Charnay, P., Birchmeier, C., 2000. A dual role of erbB2 in myelination and in expansion of the schwann cell precursor pool. J Cell Biol 148, 1035–1046.

Geller, S., Kolasa, E., Tillet, Y., Duittoz, A., Vaudin, P., 2013. Olfactory ensheathing cells form the microenvironment of migrating GnRH-1 neurons during mouse development. Glia 61, 550–566.

Giacobini, P., Kopin, A.S., Beart, P.M., Mercer, L.D., Fasolo, A., Wray, S., 2004. Cholecystokinin modulates migration of gonadotropin-releasing hormone-1 neurons. J Neurosci 24, 4737–4748.

Grinspon, R.P., 2022. Genetics of congenital central hypogonadism. Best Pract Res Clin Endocrinol Metab 36, 101599.

Guez, J., Goodrich, J.K., Moldovan, M.A., Chao, K.R., Kar, P., Panchal, R., Wilson, M.W., Laricchia, K.M., Rohlicek, G., Biba, D., Marten, D., He, Q., Darnowsky, P.W., Grant, R., Weisburd, B., Baxter, S.M., Nadeau, J., Lu, W., Jahl, S., Parsa, S., Lamane, A., DiTroia, S., Fu, J., Zhao, X., Alarmani, E., Tolonen, C., Novod, S., Bryant, S., Stevens, C., Chapman, S.B., Cusick, C., Vittal, C., Gauthier, L.D., Goldstein, J.I., Goldstein, D., King, D., Poterba, T., Tiao, G., gnom, A.D.P.C., Tranchero, M., Lotter, W., MacArthur, D.G., Brand, H., Seplyarskiy, V., Koch, E., Talkowski, M.E., Solomonson, M., Neale, B.M., O’Donnell-Luria, A., Finucane, H.K., Sunyaev, S.R., Daly, M.J., Rehm, H.L., Samocha, K.E., Karczewski, K.J., 2026. Integrating 730,947 exome sequences with clinical literature improves gene discovery. medRxiv.

Hayasaka, I., Nakatsuka, T., Fujii, T., Naruse, I., Oda, S., 1980. Polydactyly Nagoya, Pdn: A new mutant gene in the mouse. Jikken Dobutsu 29, 391–395.

Indirli, R., Cangiano, B., Profka, E., Mantovani, G., Persani, L., Arosio, M., Bonomi, M., Ferrante, E., 2019. A Rare SPRY4 Gene Mutation Is Associated With Anosmia and Adult-Onset Isolated Hypogonadotropic Hypogonadism. Front Endocrinol (Lausanne) 10, 781.

Jeong, J., Mao, J., Tenzen, T., Kottmann, A.H., McMahon, A.P., 2004. Hedgehog signaling in the neural crest cells regulates the patterning and growth of facial primordia. Genes Dev 18, 937–951.

Jin, S., Plikus, M.V., Nie, Q., 2025. CellChat for systematic analysis of cell-cell communication from single-cell transcriptomics. Nat Protoc 20, 180–219.

Katoh, H., Shibata, S., Fukuda, K., Sato, M., Satoh, E., Nagoshi, N., Minematsu, T., Matsuzaki, Y., Akazawa, C., Toyama, Y., Nakamura, M., Okano, H., 2011. The dual origin of the peripheral olfactory system: placode and neural crest. Mol Brain 4, 34.

LaMantia, A.S., Bhasin, N., Rhodes, K., Heemskerk, J., 2000. Mesenchymal/epithelial induction mediates olfactory pathway formation. Neuron 28, 411–425.

Le, T.L., Galmiche, L., Levy, J., Suwannarat, P., Hellebrekers, D.M., Morarach, K., Boismoreau, F., Theunissen, T.E., Lefebvre, M., Pelet, A., Martinovic, J., Gelot, A., Guimiot, F., Calleroz, A., Gitiaux, C., Hully, M., Goulet, O., Chardot, C., Drunat, S., Capri, Y., Bole-Feysot, C., Nitschke, P., Whalen, S., Mouthon, L., Babcock, H.E., Hofstra, R., de Coo, I.F., Tabet, A.C., Molina, T.J., Keren, B., Brooks, A., Smeets, H.J., Marklund, U., Gordon, C.T., Lyonnet, S., Amiel, J., Bondurand, N., 2021. Dysregulation of the NRG1/ERBB pathway causes a developmental disorder with gastrointestinal dysmotility in humans. J Clin Invest 131.

Lee, K.F., Simon, H., Chen, H., Bates, B., Hung, M.C., Hauser, C., 1995. Requirement for neuregulin receptor erbB2 in neural and cardiac development. Nature 378, 394–398.

Lewis, A.E., Vasudevan, H.N., O’Neill, A.K., Soriano, P., Bush, J.O., 2013. The widely used Wnt1-Cre transgene causes developmental phenotypes by ectopic activation of Wnt signaling. Dev Biol 379, 229–234.

Lewkowitz-Shpuntoff, H.M., Hughes, V.A., Plummer, L., Au, M.G., Doty, R.L., Seminara, S.B., Chan, Y.M., Pitteloud, N., Crowley, W.F., Jr., Balasubramanian, R., 2012. Olfactory phenotypic spectrum in idiopathic hypogonadotropic hypogonadism: pathophysiological and genetic implications. J Clin Endocrinol Metab 97, E136–144.

Maekawa, M., Ohta, K., Katagiri, R., Ueta, E., Naruse, I., 2005. Exencephaly induction by valproic acid in the genetic polydactyly/arhinencephaly mouse, Pdn/Pdn. Congenit Anom (Kyoto) 45, 132–136.

Matera, I., Watkins-Chow, D.E., Loftus, S.K., Hou, L., Incao, A., Silver, D.L., Rivas, C., Elliott, E.C., Baxter, L.L., Pavan, W.J., 2008. A sensitized mutagenesis screen identifies Gli3 as a modifier of Sox10 neurocristopathy. Hum Mol Genet 17, 2118–2131.

Matsuoka, T., Ahlberg, P.E., Kessaris, N., Iannarelli, P., Dennehy, U., Richardson, W.D., McMahon, A.P., Koentges, G., 2005. Neural crest origins of the neck and shoulder. Nature 436, 347–355.

Meyer, D., Birchmeier, C., 1995. Multiple essential functions of neuregulin in development. Nature 378, 386–390.

Michailov, G.V., Sereda, M.W., Brinkmann, B.G., Fischer, T.M., Haug, B., Birchmeier, C., Role, L., Lai, C., Schwab, M.H., Nave, K.A., 2004. Axonal neuregulin-1 regulates myelin sheath thickness. Science 304, 700–703.

Miller, S.R., Benito, C., Mirsky, R., Jessen, K.R., Baker, C.V.H., 2018. Neural crest Notch/Rbpj signaling regulates olfactory gliogenesis and neuronal migration. Genesis 56, e23215.

Mohsen, Z., Sim, H., Garcia-Galiano, D., Han, X., Bellefontaine, N., Saunders, T.L., Elias, C.F., 2017. Sexually dimorphic distribution of Prokr2 neurons revealed by the Prokr2-Cre mouse model. Brain Struct Funct 222, 4111–4129.

Motohashi, H., Hozawa, K., Oshima, T., Takeuchi, T., Takasaka, T., 1994. Dysgenesis of melanocytes and cochlear dysfunction in mutant microphthalmia (mi) mice. Hear Res 80, 10–20.

Murdoch, B., DelConte, C., Garcia-Castro, M.I., 2012. Pax7 lineage contributions to the mammalian neural crest. PloS one 7, e41089.

Naruse, I., Fukui, Y., Keino, H., Taniguchi, M., 1994. The arrest of luteinizing hormone-releasing hormone neuronal migration in the genetic arhinencephalic mouse embryo (Pdn/Pdn). Brain Res Dev Brain Res 81, 178–184.

Naruse, I., Ueta, E., Sumino, Y., Ogawa, M., Ishikiriyama, S., 2010. Birth defects caused by mutations in human GLI3 and mouse Gli3 genes. Congenit Anom (Kyoto) 50, 1–7.

Perera, S.N., Williams, R.M., Lyne, R., Stubbs, O., Buehler, D.P., Sauka-Spengler, T., Noda, M., Micklem, G., Southard-Smith, E.M., Baker, C.V.H., 2020. Insights into olfactory ensheathing cell development from a laser-microdissection and transcriptome-profiling approach. Glia 68, 2550–2584.

Phelps, P.E., Ha, S.M., Khankan, R.R., Mekonnen, M.A., Juarez, G., Ingraham Dixie, K.L., Chen, Y.W., Yang, X., 2025. Olfactory ensheathing cells from adult female rats are hybrid glia that promote neural repair. Elife 13.

Pingault, V., Bodereau, V., Baral, V., Marcos, S., Watanabe, Y., Chaoui, A., Fouveaut, C., Leroy, C., Verier-Mine, O., Francannet, C., Dupin-Deguine, D., Archambeaud, F., Kurtz, F.J., Young, J., Bertherat, J., Marlin, S., Goossens, M., Hardelin, J.P., Dode, C., Bondurand, N., 2013. Loss-of-function mutations in SOX10 cause Kallmann syndrome with deafness. Am J Hum Genet 92, 707–724.

Pitteloud, N., Durrani, S., Raivio, T., Sykiotis, G.P., 2010. Complex genetics in idiopathic hypogonadotropic hypogonadism. Front Horm Res 39, 142–153.

Rich, C.A., Perera, S.N., Andratschke, J., Stolt, C.C., Buehler, D.P., Southard-Smith, E.M., Wegner, M., Britsch, S., Baker, C.V.H., 2018. Olfactory ensheathing cells abutting the embryonic olfactory bulb express Frzb, whose deletion disrupts olfactory axon targeting. Glia 66, 2617–2631.

Rojas, R.A., Kutateladze, A.A., Plummer, L., Stamou, M., Keefe, D.L., Jr., Salnikov, K.B., Delaney, A., Hall, J.E., Sadreyev, R., Ji, F., Fliers, E., Gambosova, K., Quinton, R., Merino, P.M., Mericq, V., Seminara, S.B., Crowley, W.F., Jr., Balasubramanian, R., 2023. Phenotypic continuum between Waardenburg syndrome and idiopathic hypogonadotropic hypogonadism in humans with SOX10 variants. Genet Med 25, 100855.

Schimmang, T., Lemaistre, M., Vortkamp, A., Ruther, U., 1992. Expression of the zinc finger gene Gli3 is affected in the morphogenetic mouse mutant extra-toes (Xt). Development 116, 799–804.

Schwanzel-Fukuda, M., Bick, D., Pfaff, D.W., 1989. Luteinizing hormone-releasing hormone (LHRH)-expressing cells do not migrate normally in an inherited hypogonadal (Kallmann) syndrome. Brain Res Mol Brain Res 6, 311–326.

Schwanzel-Fukuda, M., Silverman, A.J., 1980. The nervus terminalis of the guinea pig: a new luteinizing hormone-releasing hormone (LHRH) neuronal system. The Journal of comparative neurology 191, 213–225.

Su, Z., He, C., 2010. Olfactory ensheathing cells: biology in neural development and regeneration. Prog Neurobiol 92, 517–532.

Sykiotis, G.P., Plummer, L., Hughes, V.A., Au, M., Durrani, S., Nayak-Young, S., Dwyer, A.A., Quinton, R., Hall, J.E., Gusella, J.F., Seminara, S.B., Crowley, W.F., Jr., Pitteloud, N., 2010. Oligogenic basis of isolated gonadotropin-releasing hormone deficiency. Proc Natl Acad Sci U S A 107, 15140–15144.

Taroc, E.Z.M., Amato, E., Jr., Semon, A.M., Dolphin, N., Beck, B., Belin, S., Poitelon, Y., Forni, P.E., 2025. Shared Lineage, Distinct Outcomes: Yap and Taz Loss Differentially Impact Schwann and Olfactory Ensheathing Cell Development Without Disrupting GnRH-1 Migration. Glia 73, 2077–2097.

Taroc, E.Z.M., Naik, A.S., Lin, J.M., Peterson, N.B., Keefe, D.L., Jr., Genis, E., Fuchs, G., Balasubramanian, R., Forni, P.E., 2020. Gli3 Regulates Vomeronasal Neurogenesis, Olfactory Ensheathing Cell Formation, and GnRH-1 Neuronal Migration. J Neurosci 40, 311–326.

Taroc, E.Z.M., Prasad, A., Lin, J.M., Forni, P.E., 2017. The terminal nerve plays a prominent role in GnRH-1 neuronal migration independent from proper olfactory and vomeronasal connections to the olfactory bulbs. Biol Open 6, 1552–1568.

Ueta, E., Nanba, E., Naruse, I., 2002. Integration of a transposon into the Gli3 gene in the Pdn mouse. Congenit Anom (Kyoto) 42, 318–322.

Vortkamp, A., Gessler, M., Grzeschik, K.H., 1991. GLI3 zinc-finger gene interrupted by translocations in Greig syndrome families. Nature 352, 539–540.

Wang, C., Pan, Y., Wang, B., 2007. A hypermorphic mouse Gli3 allele results in a polydactylous limb phenotype. Dev Dyn 236, 769–776.

Wray, S., 2001. Development of luteinizing hormone releasing hormone neurones. J Neuroendocrinol 13, 3–11.

Yang, X., Ji, C., Liu, X., Zheng, C., Zhang, Y., Shen, R., Zhou, Z., 2022. The significance of the neuregulin-1/ErbB signaling pathway and its effect on Sox10 expression in the development of terminally differentiated Schwann cells in vitro. Int J Neurosci 132, 171–180.

Zhao, H., Wang, P., Jiao, Y., Huang, H., Yu, M., He, Q., Pan, C., Guo, S., Huang, W., Jia, Y., Kong, Q., Peng, H., Han, Y., Hou, Y., Ren, Z., Tao, Y., Huang, F., Jiang, H., Sun, S., Dong, Y., Lin, J., Yin, C., Zhu, X., Chen, F., Ding, Y., 2026. HER2 deficiency causes a developmental disorder with growth retardation and craniofacial malformations. J Clin Invest 136.

