## Supplementary figures and images for "Olfactory Neuron-to-Glia Signaling Controls Olfactory Ensheathing Cell Development and GnRH-1 Neuronal Migration"

### S1

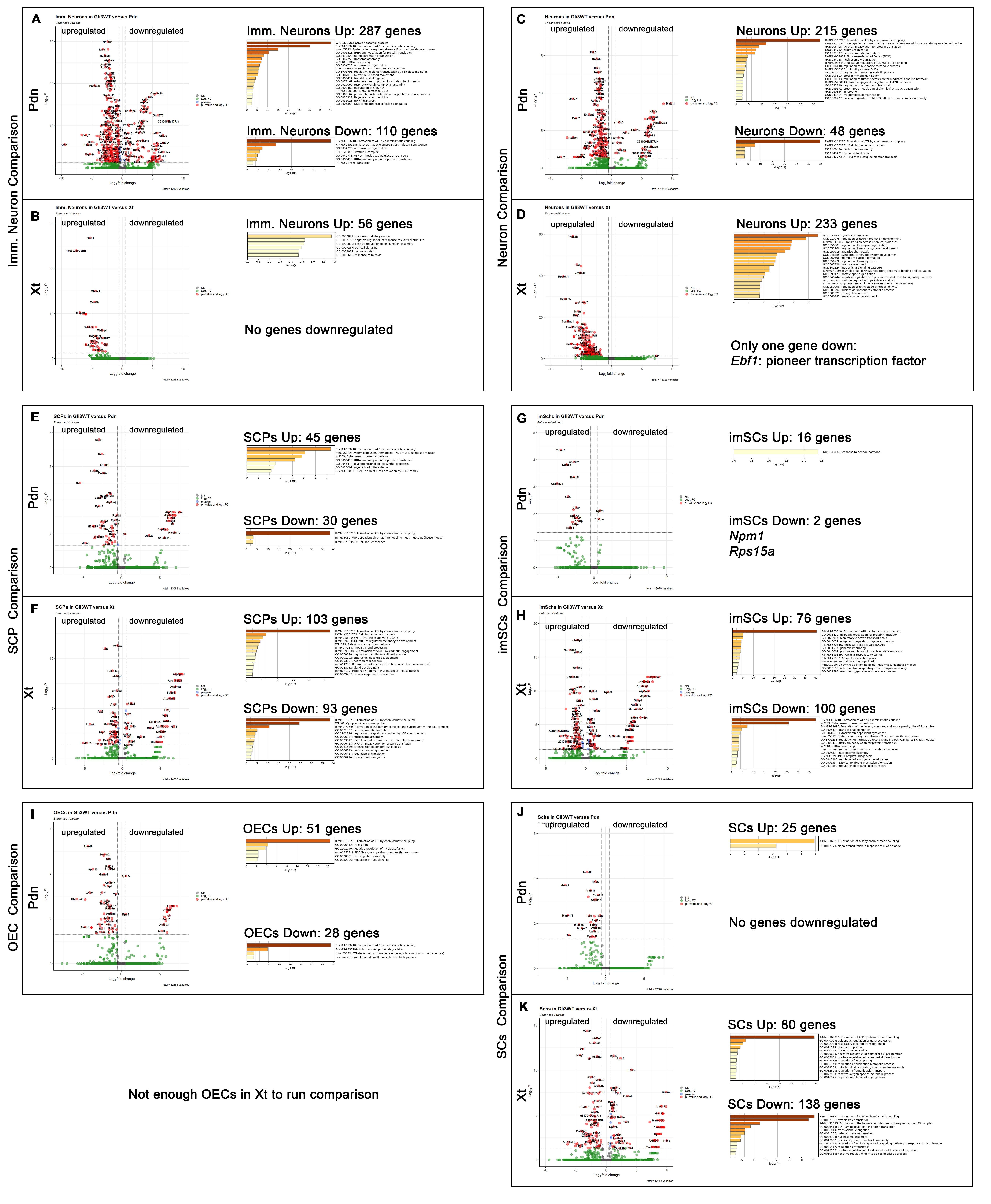

### S2

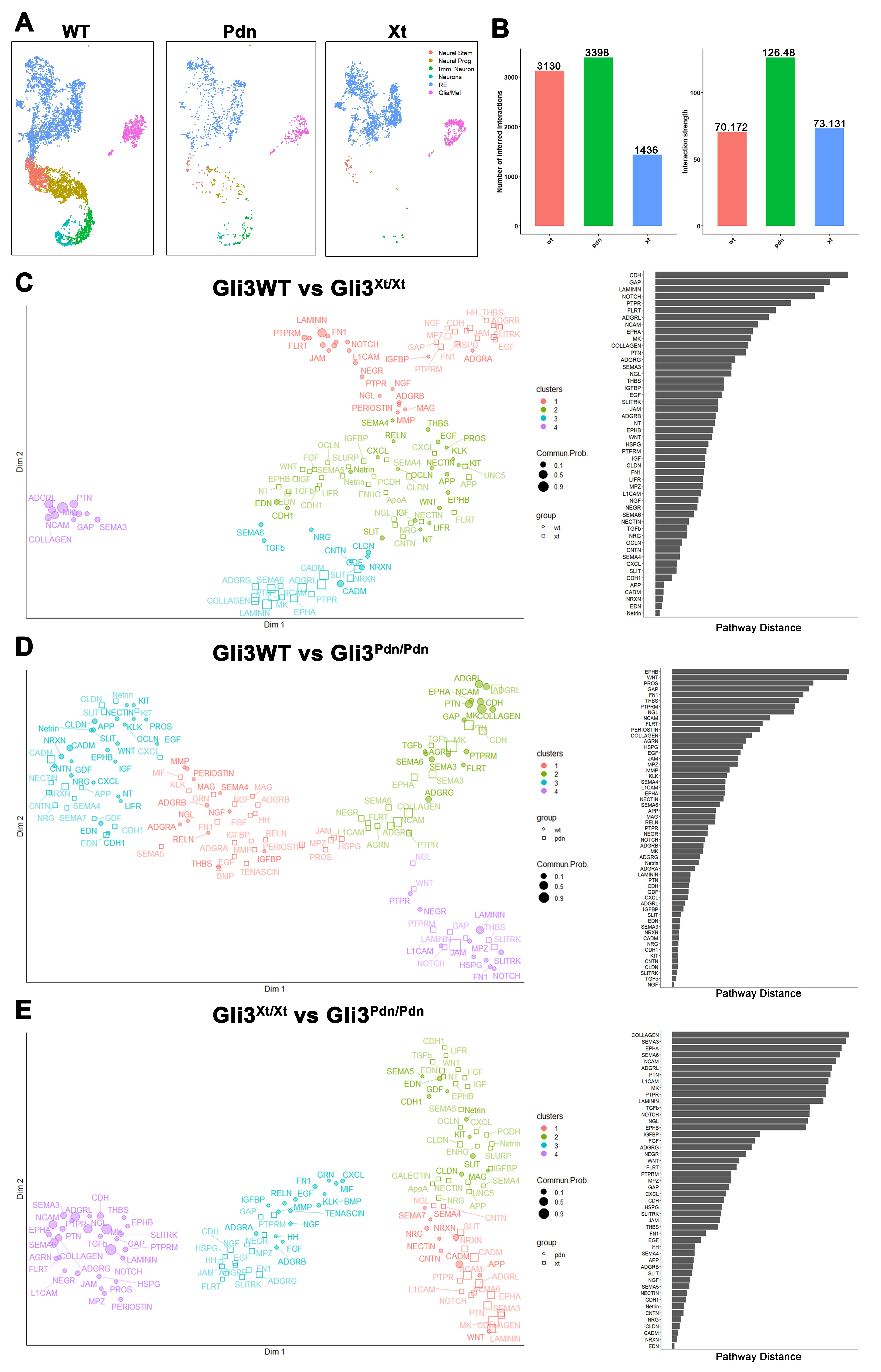

### S3

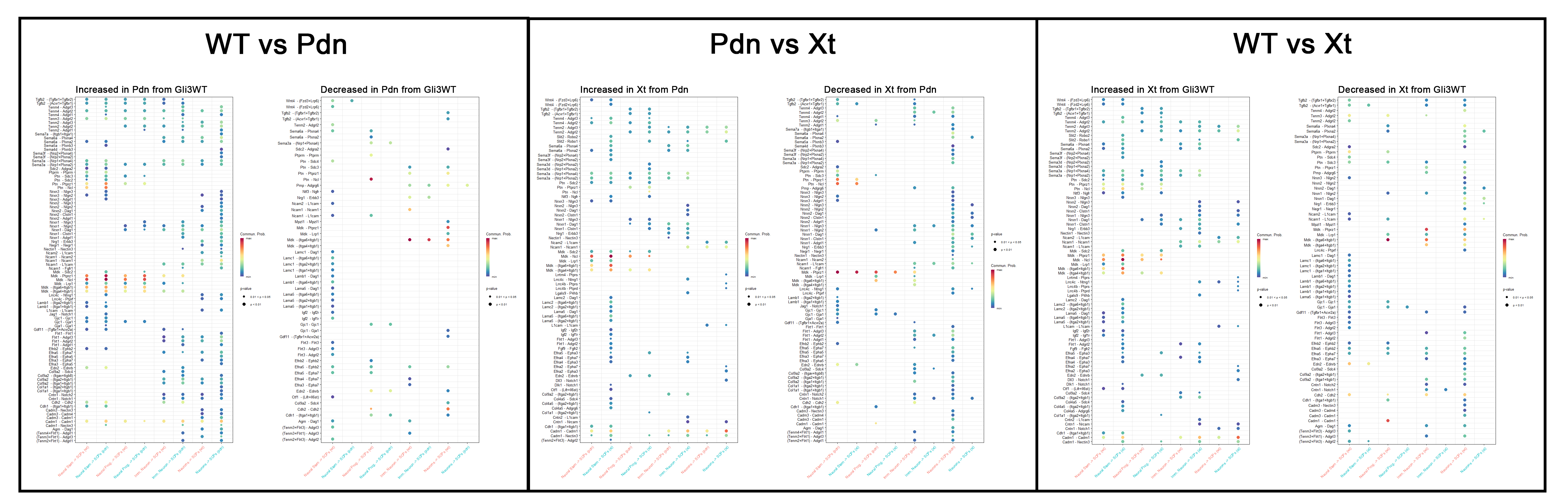
